# Notch restrains ERK pulse frequency, and ERK maintains Notch ligands in primary human keratinocytes

**DOI:** 10.64898/2026.12.12.773542

**Authors:** Purna Gadre, Pavlina Markova, Joanna Sobska, Fiona M. Watt

## Abstract

ERK MAPK and Notch signaling both play important roles in regulating the epidermal stem cell compartment, with ERK activity required for stem cell maintenance and Notch activation promoting the onset of differentiation. To investigate how these two pathways interact and on what timescale, we performed live-cell imaging using a kinase translocation reporter to monitor ERK dynamics in primary human keratinocytes. We found that DAPT-mediated Notch inhibition increased ERK pulse frequency. In contrast, two independent Notch-activating perturbations, inhibition of neddylation and overexpression of the NOTCH1 intracellular domain, reduced it. In each perturbation, pulse frequency and differentiation marker expression changed in opposite directions. Notch perturbations also affected levels of commitment-associated protein phosphatases, with DAPT treatment decreasing expression of DUSP6 and PPP3CA and Notch activation increasing DUSP10. MEK inhibition reduced expression of the Notch ligands DLL1 and JAG1 before the onset of differentiation. Presentation of immobilized DLL1 or JAG1 reduced mean ERK activity in receiving cells without altering pulse frequency. Together, these results indicate that Notch and ERK are reciprocally coupled in primary human keratinocytes. The two features of ERK activity respond to different Notch inputs, with perturbations downstream of ligand binding acting on pulse frequency and ligand presentation acting on mean activity. This suggests that a feedback loop between ERK and Notch pathways could control exit from the stem cell compartment.

## Introduction

In human interfollicular epidermis, stem cells reside in the basal layer, and a balance between proliferation and differentiation maintains tissue homeostasis. Single-cell transcriptomic analysis of adult epidermis has uncovered heterogeneity within the stem cell population (Wang et al., 2020; Negri et al., 2023). Notably, canonical stem cell markers are not co-expressed across pseudotime-derived stem cell states (Negri et al., 2023). These observations suggest two models: the basal states may represent distinct stem cell populations that coexist, or stem cells may transition through successive intermediates that eventually lead to exit from the stem cell compartment. In either model, maintaining a balance between proliferation and commitment requires coordination among signaling pathways that regulate cell fate.

Extracellular signal-regulated kinase (ERK)/ mitogen-activated protein kinase (MAPK) and Notch regulate stem cell fate and act in opposing directions on the balance between self-renewal and commitment. In keratinocytes, ERK is activated by epidermal growth factor receptor (EGFR) ligands (TGFα, amphiregulin, epiregulin) in an autocrine manner (Coffey et al., 1987; Cook et al., 1991; Shirakata et al., 2000), by fibroblast-derived keratinocyte growth factor in a paracrine manner (Rubin et al., 1989), and by adhesion to the extracellular matrix through integrins (Mainiero et al., 1997; Zhu et al., 1999). ERK signaling regulates epidermal stem cell proliferation (Dumesic et al., 2009), and combined loss of Mek1 and Mek2 abolishes ERK1/2 phosphorylation, leading to hypoproliferation (Scholl et al., 2007). A network of protein phosphatases, including DUSP6 and DUSP10, modulates ERK activity and regulates commitment to differentiation (Mishra et al., 2017). Canonical Notch signaling, on the other hand, induces differentiation and represses basal cell fate (Blanpain et al., 2006), upregulating the transcription factor IRF6 (Restivo et al., 2011; Oberbeck et al., 2019). Expression of the Notch ligands Delta-like-1 (DLL1), Jagged-1 (JAG1) and Jagged-2 (JAG2) is enriched in basal stem cell states, whereas NOTCH1 is most abundant in a commitment state (Transition I), and NOTCH2 and NOTCH3 in the suprabasal spinous and granular differentiating layers (Negri et al., 2023). Furthermore, Jagged1 presented on adhesive substrates triggers differentiation of human keratinocytes (Negri et al., 2019). Whether Notch and ERK are coupled or act in parallel in human epidermal stem cells remains unclear.

Previous investigations into crosstalk between ERK and Notch pathways in keratinocytes have focused predominantly on protein abundance. EGFR signaling represses NOTCH1 transcription through c-Jun-mediated suppression of p53 (Kolev et al., 2008), and Notch signaling induces receptor protein tyrosine phosphatase PTPRK, which dephosphorylates EGFR (Xu et al., 2005; Xu et al., 2015). Changes in EGFR phosphorylation are expected to alter the level of ERK activity, although neither study measured it. Moreover, ERK activity levels only partially predict cell fate. ERK activity dynamics, such as pulse frequency and amplitude, also shape the downstream transcriptional responses (Ram et al., 2023). In mouse epidermis, ERK activation waves correlate with the G2/M transition (Hiratsuka et al., 2015), whereas in cultured human keratinocytes, ERK activity shifts from sustained high to pulsatile to low during differentiation (Hiratsuka et al., 2020). Combined with the distribution of ligands and receptors described above, this predicts that ligand-presenting cells have high ERK activity and that cells in the NOTCH1-expressing transition state have low ERK activity. We therefore asked whether Notch signaling modulates ERK dynamics in primary human keratinocytes, and whether ERK reciprocally shapes the Notch pathway.

To address these questions, we combined live imaging of an ERK biosensor in primary human keratinocytes with gain- and loss-of-function perturbations of Notch signaling. Using this approach, we provide evidence for a reciprocal regulatory loop in which Notch is coupled to ERK through pulse frequency, linking the ligand-presenting stem cell state to the signal-receiving state.

## Results

### The ERK-KTR reports the ERK activity dynamics in primary human keratinocytes

To measure ERK activity in single cells, we used ERK-KTR-BFP, a BFP-tagged version of the ERK kinase translocation reporter (Regot et al., 2014; Goglia et al., 2020). Primary human keratinocytes were transduced with a lentivirus carrying ERK-KTR-BFP and seeded onto the mitotically inactivated J2-3T3 cells (Figs. 1A-1C). Cells that had not attached within 1 h were washed off, enriching for β1-integrin-high, clonogenic keratinocytes (Jones & Watt, 1993). Nuclei were labeled with BioTracker 650, segmented using StarDist (Schmidt et al., 2018), and tracked in TrackMate (Tinevez et al., 2017; Ershov et al., 2022) for 12 h at 6-min intervals (Fig. 1D). The cytoplasm-to-nucleus (C/N) intensity ratio, hereafter referred to as the ‘ERK activity’, was calculated for every cell at each frame from a ring around the nuclear mask generated with scikit-image (Fig. 1D-c). The division rate in the DMSO-treated control did not decline through the 12 h of imaging (Fig. S1A), indicating that the cells continued to proliferate throughout the imaging period.

**Fig. 1:**
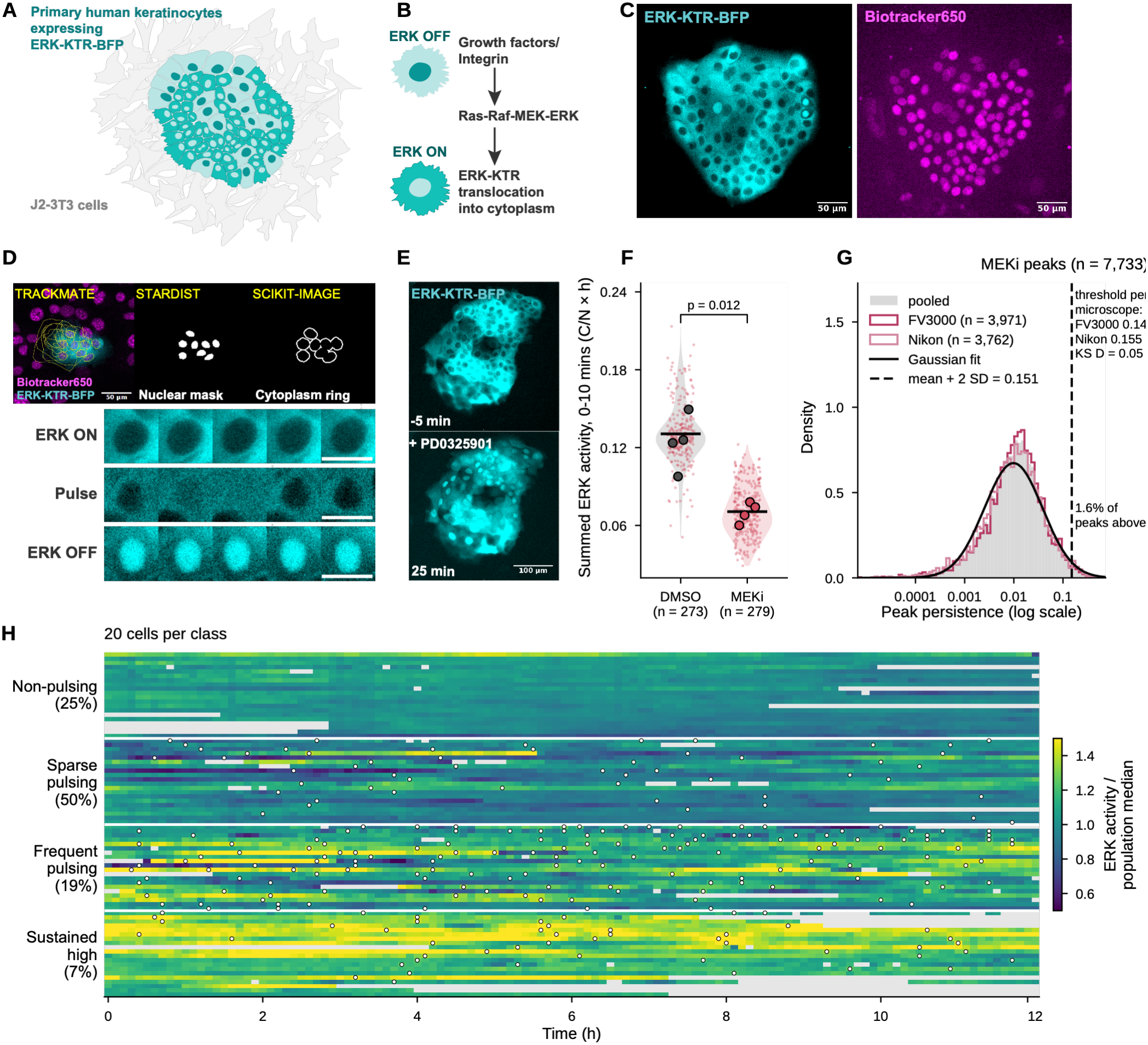
Keratinocytes show heterogeneous ERK pulsing. **(A)** Schematic of a primary human keratinocyte colony expressing the ERK-KTR reporter and seeded on mitotically inactivated J2-3T3 cells. **(B)** Growth factor- or integrin-mediated Ras-MAPK signaling activates ERK, which phosphorylates the KTR and exports it from the nucleus. The cytoplasm/nucleus (C/N) intensity ratio reports ERK activity. **(C)** Representative image of a keratinocyte colony expressing ERK-KTR-BFP (cyan), stained with Biotracker650 to mark the nuclei (magenta). Scale bar, 50 *µ*m. **(D)** Schematic of the image analysis pipeline: tracking in TrackMate, nuclear segmentation using StarDist, and a scikit-image-generated cytoplasmic ring mask. **(E)** Images of the same colony before (top) and after (bottom) MEK inhibition with PD0325901 (0.5 *µ*M), showing the ERK-KTR moving into the nucleus. Time after treatment: 25 min. Scale bar, 100 *µ*m. **(F)** Mean ERK activity (fluorescence intensity C/N) per cell over the first 10 mins from the start of imaging for DMSO and PD0325901 (0.5 *µ*M). Small points: cells; large points: replicate means; horizontal bar: mean of all cells. p: paired t-test on replicate means. 552 cells imaged in 4 independent experiments. **(G)** log10(persistence) of all ERK peaks in PD0325901-treated cells, where peaks reflect noise. Filled histogram: all peaks pooled in PD0325901-treated (MEK1/2 inhibited) background; outlines: microscopes Evident FV3000 and Nikon Spinning Disc. Persistence distributions were consistent across microscopes (KS D = 0.05). Solid line: Gaussian fit, dashed line: pulse threshold at mean + 2 SD (0.151). 1.6% of peaks in the MEK1/2 inhibited background lie above it. Each microscope’s own threshold is given in the panel. **(H)** ERK activity of DMSO-treated cells over 12 h, grouped into four behavior classes. Sustained high: median ERK (relative to the DMSO median of the same microscope) in the top 10% for that microscope, and not frequent pulsing. Of the remaining cells, non-pulsing: no pulse; frequent pulsing: pulse rate in the top quarter of pulsing cells of that microscope; sparse pulsing: all other cells with at least one pulse. 20 cells are shown per class, chosen at evenly spaced quantiles of the class’s pulse rate. The percentage under each class name is that class’s share of all DMSO-treated cells. Color: ERK activity relative to the population median (0.5–2.0); white dots: pulses (peaks with persistence above the threshold derived from MEK1/2 inhibited background, Fig. S2).

Attachment to the extracellular matrix through β1 integrins activates the ERK-MAPK cascade in the human keratinocytes (Zhu et al., 1999). To provide a matrix attachment cue, keratinocytes expressing ERK-KTR-BFP were seeded on the fibronectin-coated glass slides and imaged while they spread (Fig. S1B). Within a cell, an increase in cell area between two successive frames was accompanied by an increase in ERK activity over the same interval (Fig. S1C-E). Therefore, ERK-KTR-BFP was consistent with adhesion-induced ERK activation in keratinocytes (Mainiero et al., 1997).

To validate the ERK-KTR-BFP sensor, we inhibited the upstream kinases MEK1/2 (Crews et al., 1992) by treating the cells with PD0325901. The sensor translocated to the nucleus within 25 minutes of inhibitor addition (Fig. 1E). To quantify the sensor’s dynamic range, we imaged DMSO- and MEK inhibitor-treated cells within one hour of drug addition. Quantification of mean ERK activity in the first 10 minutes of imaging (ERK activity averaged over 10 minutes in every cell) is shown in Fig. 1F.

ERK pulses (transient rises and falls of ERK activity, Fig. 1D) were detected as peaks in single-cell traces. Each peak was described by its persistence: the prominence of the peak above the surrounding trace (see Methods). Since MEK1/2 inhibition abolishes ERK pulsing, peaks detected in this background were expected to arise from errors in segmentation and tracking, cell movement, or focus drift. We therefore measured the persistence of all peaks detected in MEK-inhibited cells over 12 h of imaging on two different microscopes (Fig. 1G; light and dark pink, log scale). The distributions from the two microscopes were well described by log-normal fits and were similar (Kolmogorov-Smirnov (KS) D close to 0 rather than 1; Fig. 1G). We set the threshold at the mean + 2 SD of the pooled log10(persistence) distribution, corresponding to a persistence of 0.151 and excluding about 98% of false peaks (Fig. 1G, Fig. S2A). Peaks above this threshold were classified as ERK activity pulses (applied to individual traces in Fig. S2C). This threshold does not affect the results (see Figs. S3F, S4F, S5H).

Previous studies did not distinguish between keratinocytes that pulse rarely and cells that pulse often (Hiratsuka et al., 2020). Therefore, it remains unclear whether differences in pulse frequency are associated with different cell fates. To test this, we classified DMSO-treated cells into four types of ERK dynamic behavior (Figs. 1H and S2D): non-pulsing, sparse-pulsing (rate below the 75th percentile of pulsing control cells), frequent-pulsing (rate above the 75th percentile), and sustained-high (see Methods). This threshold did not affect the results obtained (Figs. S3H, S4I, S5J).

### Notch inhibition increases ERK pulse frequency

Notch signaling induces differentiation of keratinocytes (Rangarajan et al., 2001; Blanpain et al., 2006), and EGFR signaling suppresses transcription of NOTCH1 (Kolev et al., 2008). To examine whether Notch regulates ERK dynamics in human epidermal stem cells, Notch signaling was inhibited using DAPT (20 *µ*M). DAPT treatment reduced expression of the Notch target IRF6 (Fig. 2A). DAPT treatment did not change mean ERK activity over time (Figs. 2C and S3D). We observed a trend towards increased cell division (p = 0.079; Fig. S3C), consistent with the increased colony-forming efficiency of keratinocytes upon blocking Notch signaling (Lowell et al., 2000).

**Fig. 2:**
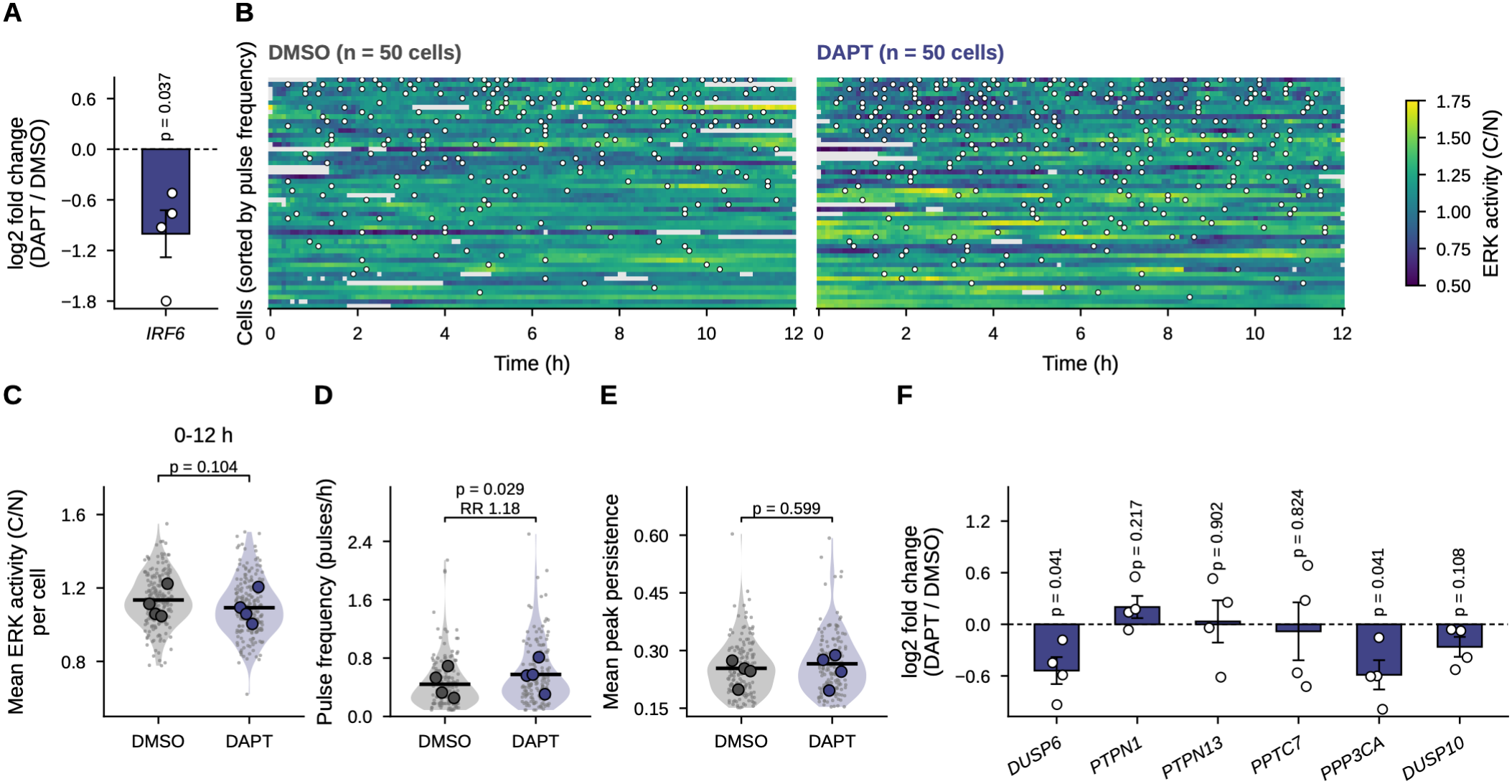
Notch inhibition with DAPT increases ERK pulsing. **(A)** RT-qPCR of the Notch target IRF6 after 24 h of DAPT treatment (20 *µ*M): log2 fold change over DMSO control. Bars: mean of 4 independent experiments; error bars: SEM; points: experiments. p-value: one-sample t-test of ΔΔCt across experiments. **(B)** ERK activity (C/N) over 12 h in DMSO- and DAPT-treated cells, 50 cells per condition shown (n = 432 cells, 4 independent replicates). Dots: pulses (persistence ≥ 0.151, Fig. 1G). **(C)** Mean ERK activity per cell over 0–12 h from the start of imaging. Violins and small points: cells; large points: replicate means; line: mean of the replicate means. p, paired t-test on replicate means. The mean ERK activity over time is in Fig. S3D. **(D)** Pulse frequency of pulsing cells, shown as in C; p and rate ratio (RR, DAPT/DMSO) from a zero-truncated negative binomial GLMM, with log Observation hours as an offset and replicate as a random effect (random intercept and treatment slope). **(E)** Mean peak persistence per pulsing cell, shown as in C; fold change and p from a linear mixed model of log(mean peak persistence) with replicate as a random effect (random intercept and treatment slope). **(F)** RT-qPCR of ERK phosphatases (DUSP6, PTPN1, PTPN13, PPTC7, PPP3CA, DUSP10) after 24 h treatment with DAPT in 4 independent experiments, shown as in A.

We quantified pulsing in two ways: the pulse rate, which is the number of pulses per cell per hour across all cells, measured every 30 minutes across the recording; and the pulse frequency, the number of pulses per hour in cells that pulsed at least once. DAPT-mediated Notch inhibition increased ERK pulse frequency by 18% (Fig. 2D), whereas it did not significantly change the pulse rate (Fig. S3E). We confirmed that the increase in pulse frequency remained unaffected by the selected persistence threshold from Fig. 1G (Fig. S3F). Since ERK-KTR also responds to CDK1 activity during G2 and to CDK2 activity across S and G2 phases (Ponsioen et al., 2021; Hoffman et al., 2025), we repeated the analysis excluding cells that divided during the recording; the increase in pulse frequency was retained (Fig. S3F: dashed lines). DAPT treatment also showed an increasing trend in the fraction of frequent-pulsing cells (p = 0.070; Fig. S3G). Together, these results indicate that DAPT-mediated Notch inhibition increases ERK pulse frequency without altering mean activity.

### Notch activation reduces ERK pulse frequency

To upregulate Notch activity, we used the NEDD8-activating enzyme inhibitor MLN4924 (0.5 *µ*M). Neddylation is required for activity of cullin-RING ligases, including the SCF-FBXW7 complex that degrades the Notch intracellular domain (NICD) (Öberg et al., 2001; Gupta-Rossi et al., 2001; Soucy et al., 2009). Therefore, MLN4924 treatment is expected to stabilize NICD. Consistent with this, 24-hour treatment with MLN4924 increased expression of the Notch target IRF6 (Fig. 3A), and a recent study reported that 16 h MLN4924 treatment alters keratinocyte differentiation and IRF6 expression (Winge et al., 2026). We imaged treated cells within one hour after addition of MLN4924, so that the recording covers 1–13 h of treatment, as in the DAPT experiment. During this period, MLN4924 treatment did not change the cell division rate (Fig. S4C).

**Fig. 3:**
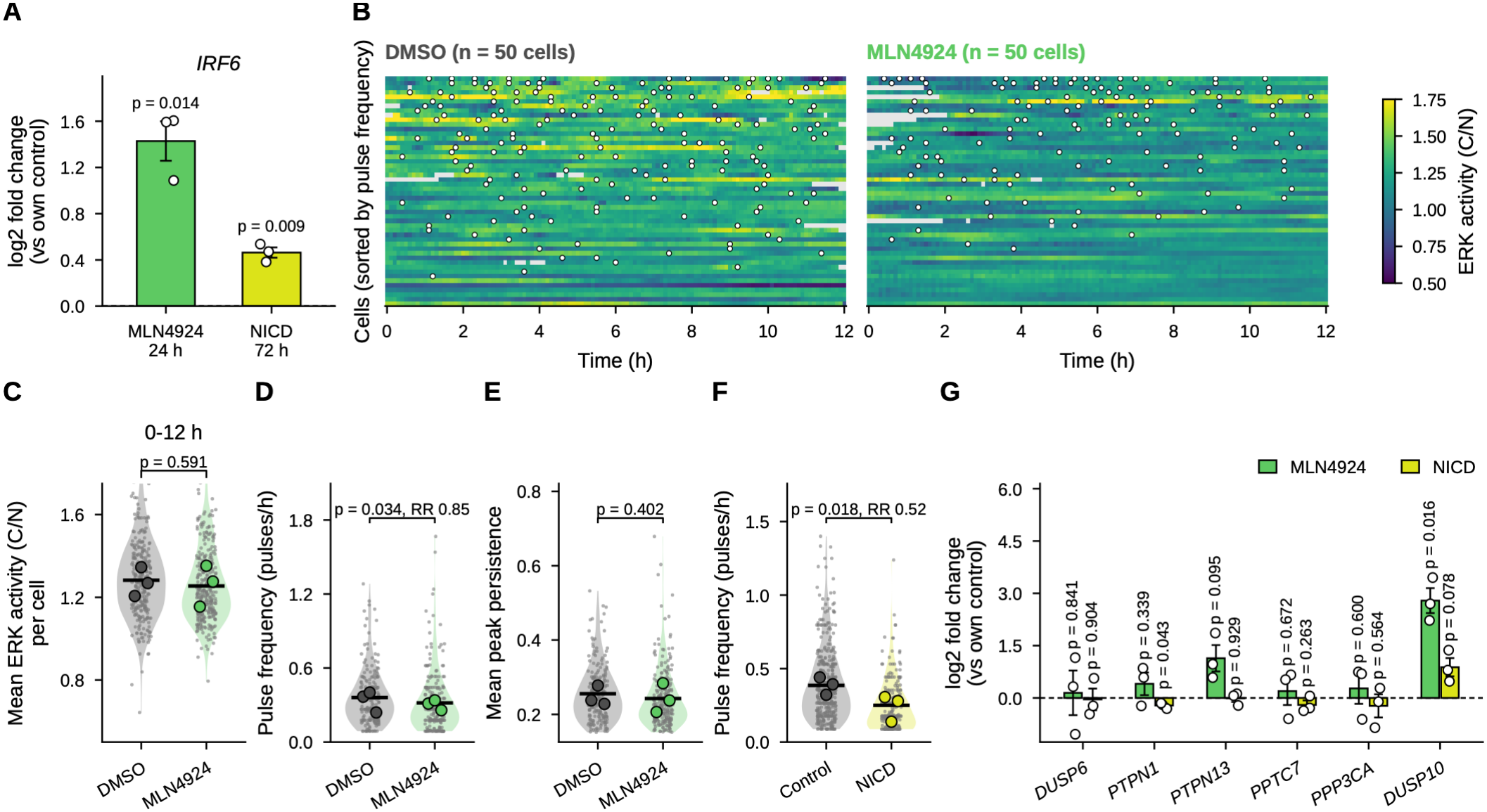
Notch activation reduces ERK pulsing. **(A)** RT-qPCR of the Notch target gene IRF6 in cells treated with the NEDD8-activating enzyme inhibitor MLN4924 (0.5 *µ*M) vs DMSO for 24 h, and in 4-OHT-induced (10 *µ*M) NICD-overexpressing cells vs uninduced control after 72 h. Bars: mean of 3 (MLN4924) and 3 (NICD) independent experiments; error bars: SEM; points: individual experiments. p, one-sample t-test of ΔΔCt across experiments. **(B)** ERK activity (C/N) over 0–12 h in cells treated with DMSO or MLN4924 (0.5 *µ*M), 50 cells per condition shown (n = 599 cells, 3 independent experiments). White dots: pulses. **(C)** Mean ERK activity per cell over 0–12 h from the start of imaging, shown as in Fig. 2C. p, paired t-test on replicate means. The mean ERK activity over time is in Fig. S4D. **(D)** Pulse frequency of pulsing cells, MLN4924 vs DMSO; rate ratio (RR) and p from a zero-truncated negative binomial GLMM as in Fig. 2D. **(E)** Mean peak persistence per pulsing cell, MLN4924 vs DMSO; fold change and p from a linear mixed model of log(mean peak persistence) as in Fig. 2E. **(F)** Pulse frequency of pulsing cells in NICD cells treated with 4-OHT or vehicle, imaged from 48 to 60 h after treatment; same analysis as in D (n = 963 cells, 3 independent experiments). **(G)** RT-qPCR of ERK phosphatases (DUSP6, PTPN1, PTPN13, PPTC7, PPP3CA, DUSP10) in MLN4924- vs DMSO-treated cells after 24 h and in 4-OHT-treated (NICD) vs vehicle-treated (control) cells after 72 h, shown as in A

MLN4924 treatment did not change mean ERK activity over time (Figs. 3C and S4D). MLN4924 treatment reduced ERK pulse frequency by 15% (Fig. 3D). The reduction remained unaffected by the selected persistence threshold from Fig. 1G and by the exclusion of dividing cells (Fig. S4F). MLN4924 treatment also altered the proportions of cells in the different ERK dynamic behavior classes, significantly increasing the fraction of sparse-pulsing cells (Fig. S4H). Notch inhibition and Notch activation therefore changed pulse frequency in opposite directions under matched treatment conditions, without altering mean ERK activity.

Since MLN4924 inhibits neddylation globally and stabilizes the substrates of all cullin-RING ligases, we used a second perturbation to test whether the reduction in pulse frequency could be attributed to Notch signaling. NICD was overexpressed using a 4-OHT-inducible NICD-ER construct (Estrach et al., 2006), delivered to keratinocytes via a retroviral vector. The cells were stimulated with 4-OHT (10 *µ*M) or vehicle (ethanol:isopropanol 95:5) for 48 h and imaged subsequently. NICD induction increased expression of the Notch target gene IRF6 at 72 h (Fig. 3A). It also significantly reduced the number of dividing cells (Fig. S5G), consistent with the role of Notch in promoting keratinocyte differentiation (Blanpain et al., 2006). Furthermore, NICD induction significantly reduced ERK pulse frequency, by 48% (Fig. 3F). The reduction remained unaffected by the selected persistence threshold from Fig. 1G (Fig. S5H) and by exclusion of dividing cells (Fig. S5H: dashed lines). NICD induction also altered the proportions of cells in the ERK dynamic behavior classes, significantly decreasing the fraction of frequently pulsing cells (Fig. S5I). Although we observed a small yet significant increase in mean ERK activity (Fig. S5D), expression of the AP-1 target genes, c-FOS and c-JUN, remained unaltered at 72 h (Fig. S5A). Since neither MLN4924 nor DAPT treatment changed mean ERK activity, the increase in ERK activity could be a possible off-target effect of 4-OHT.

Together, these results show that the effect of neddylation inhibition is reproduced by direct overexpression of the NICD. Combined with the increased pulse frequency upon DAPT-mediated Notch inhibition (Fig. 2), our results indicate that Notch restrains ERK pulse frequency.

### Notch inhibition and activation engage distinct protein phosphatases

A network of interacting protein phosphatases acts as a commitment switch during exit from the epidermal stem cell compartment (Mishra et al., 2017). Two of these, DUSP6 and DUSP10, have been implicated in decreasing ERK pulses and mean ERK activity, respectively (Hiratsuka et al., 2020). Therefore, we asked whether Notch regulates their expression.

DAPT-mediated Notch inhibition reduced DUSP6 (1.45-fold) and PPP3CA (1.5-fold), without affecting DUSP10 (Fig. 2F). Conversely, Notch activation increased DUSP10 (6.9-fold) upon MLN4924 treatment (Fig. 3G) and upon NICD induction (1.8-fold, p = 0.078; Fig. 3G), without affecting DUSP6. NICD induction also caused a small reduction in PTPN1 (Fig. 3G).

We also examined two markers of keratinocyte differentiation. Notch inhibition reduced involucrin (IVL) expression (Fig. S3A) and the transglutaminase (TGM1)-positive colony area (Fig. S3B), with a trend towards increased cell division, consistent with the loss of two pro-commitment phosphatases DUSP6 and PPP3CA (Mishra et al., 2017). MLN4924 treatment increased the IVL-positive area of colonies (Fig. S4B). Since these measurements were made at 24 h (for DAPT and MLN4924 treatments) and 72 h (for NICD induction), they might reflect the commitment state rather than an effect on ERK dynamics, which was observed on shorter timescales (0-13 h for drug perturbations and 48-60 h for NICD).

### ERK activity regulates expression of Notch ligands

Having established that Notch regulates ERK dynamics, we asked whether, reciprocally, ERK regulates the Notch pathway. EGFR signaling suppresses NOTCH1 transcription in keratinocytes (Kolev et al., 2008). However, ERK signaling lies downstream of several receptors in addition to EGFR, including β1-integrins and FGF. Therefore, we inhibited ERK activity at the level of the upstream kinase using the MEK1/2 inhibitor PD0325901 (0.5 *µ*M). MEK inhibition abolished ERK activity, which remained low at 6 h and 22 h of treatment (Fig. 4A), and also reduced c-FOS levels (Fig. S6A). In contrast, c-JUN levels were elevated at both time points (Fig. S6A).

**Fig. 4:**
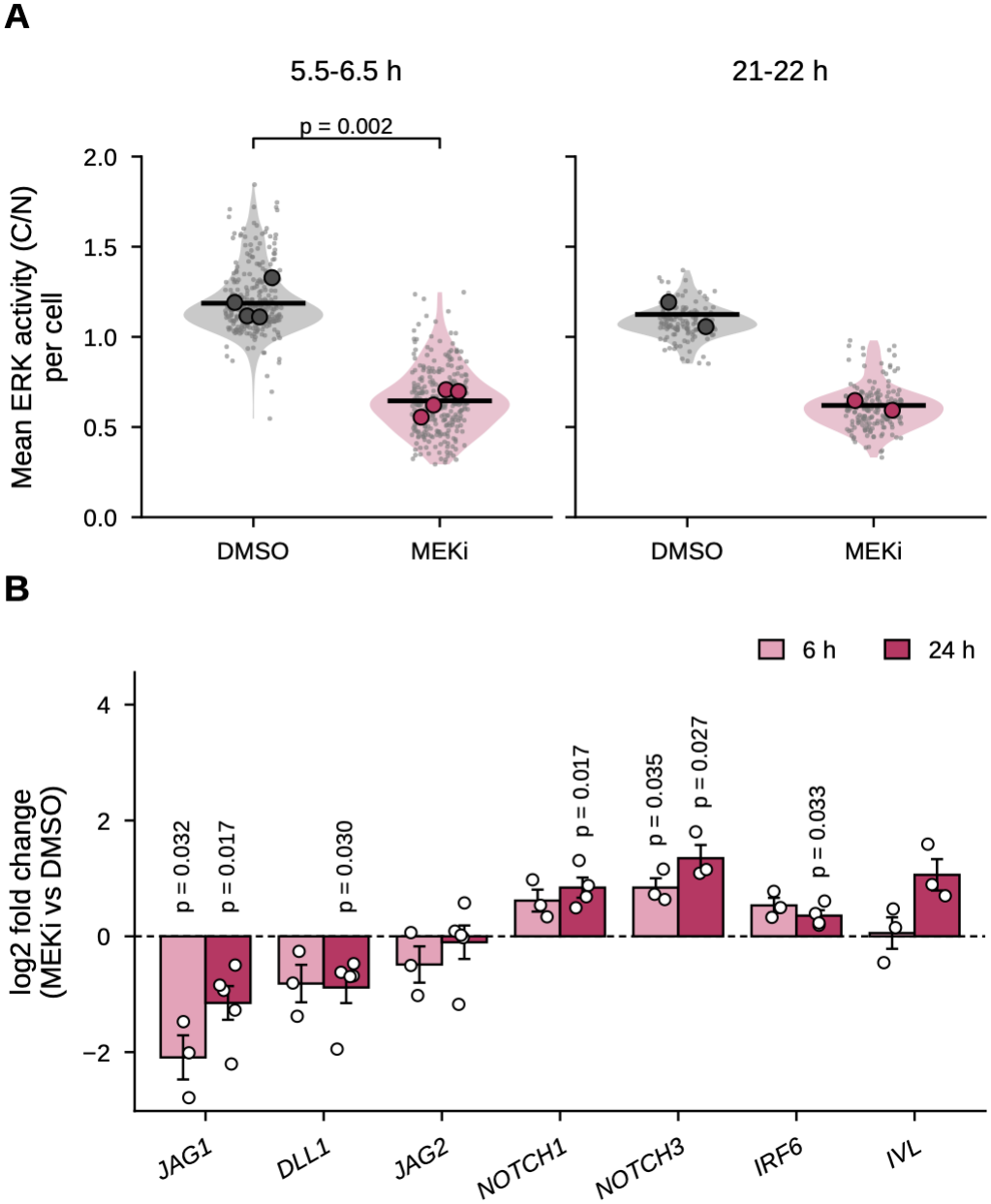
ERK activity maintains Notch ligand expression. **(A)** Mean ERK activity (C/N) per cell in DMSO- and PD0325901-treated (MEK1/2 inhibition, 0.5 *µ*M) cells at 5.5–6.5 h and 21–22 h after start of imaging. Violins and small points: cells; large points: replicate means; line: mean of replicate means. p: paired t-test on replicate means. (n = 931 cells). **(B)** mRNA of the Notch ligands JAG1, DLL1, JAG2, and of NOTCH1, NOTCH3, IRF6 and IVL, by RT-qPCR after 6 h (light) and 24 h (dark) of MEK1/2 inhibition, as log2 fold change over DMSO. Bars: mean of independent experiments; error bars: SEM; points: experiments. p: t-test of ΔΔCt across experiments. p-values are shown when p < 0.05.

MEK inhibition for 24 h reduced mRNA levels of the Notch ligand DLL1 by 1.8-fold and JAG1 by 2.2-fold (Fig. 4B). Jagged1 protein levels showed a decreasing trend, which did not reach significance (p = 0.190 intensity, p = 0.310 positive area; Figs. S6C-S6E). The decrease in ligands was already apparent at 6 h, with a 4.3-fold reduction in JAG1 and a 1.8-fold decreasing trend in DLL1 (p = 0.127). Levels of involucrin (IVL) were unchanged at 6 h (p = 0.856; Fig. 4B). IVL tended to increase only by 24 h (2.1-fold, p = 0.059), indicating that loss of Notch ligands precedes the onset of the differentiation program.

MEK inhibition also increased the levels of the receptors NOTCH1 (1.8-fold) and NOTCH3 (2.5-fold) and of the Notch target IRF6 (1.3-fold) at 24 h (Fig. 4B). The NOTCH1 increase is consistent with the suppression of NOTCH1 transcription by EGFR signaling (Kolev et al., 2008). These changes were also evident at 6 h: NOTCH3 was significantly increased (1.8-fold), whereas NOTCH1 (1.5-fold, p = 0.082) and IRF6 (1.4-fold, p = 0.055) showed an increasing trend (Fig. 4B).

Single-cell analysis of the epidermis has revealed that Notch ligands and receptors are differentially expressed in the epidermal layers, with DLL1 and JAG1 enriched in basal stem cells and NOTCH1 and NOTCH3 in suprabasal cells (Negri et al., 2023). These transcript changes resemble the ligand-to-receptor switch seen between basal and suprabasal cells in the epidermis. Since these results describe bulk measurements, a single-cell transcriptomic time course of MEK inhibition would show whether the switch precedes commitment to differentiation.

### Immobilized Notch ligand lowers ERK activity

Since ERK activity maintains Notch ligand expression, ERK-high cells would be expected to present more ligand to their neighbors. To test this, cells were seeded on glass coated with fibronectin and Protein G, onto which recombinant Fc-tagged DLL1, JAG1, or the anti-B2MG antibody was immobilized (Fig. 5A) (Negri et al., 2019). IRF6 and IVL levels were unchanged at 5 h and increased by 10 h on both ligands relative to the substrate-matched control (Fig. 5B). The mean ERK activity was lower on both DLL1 and JAG1 than on the substrate-matched control (Fig. 5C). Pulse frequency did not alter on either substrate (Fig. S7B), unlike the effects of MLN4924 treatment or NICD induction. The absence of an effect on pulse frequency could arise from the difference in the microenvironment: the ligand-coated substrates lack supporting feeder cells, and the keratinocytes lack cell-cell contact for most of the recording period.

**Fig. 5:**
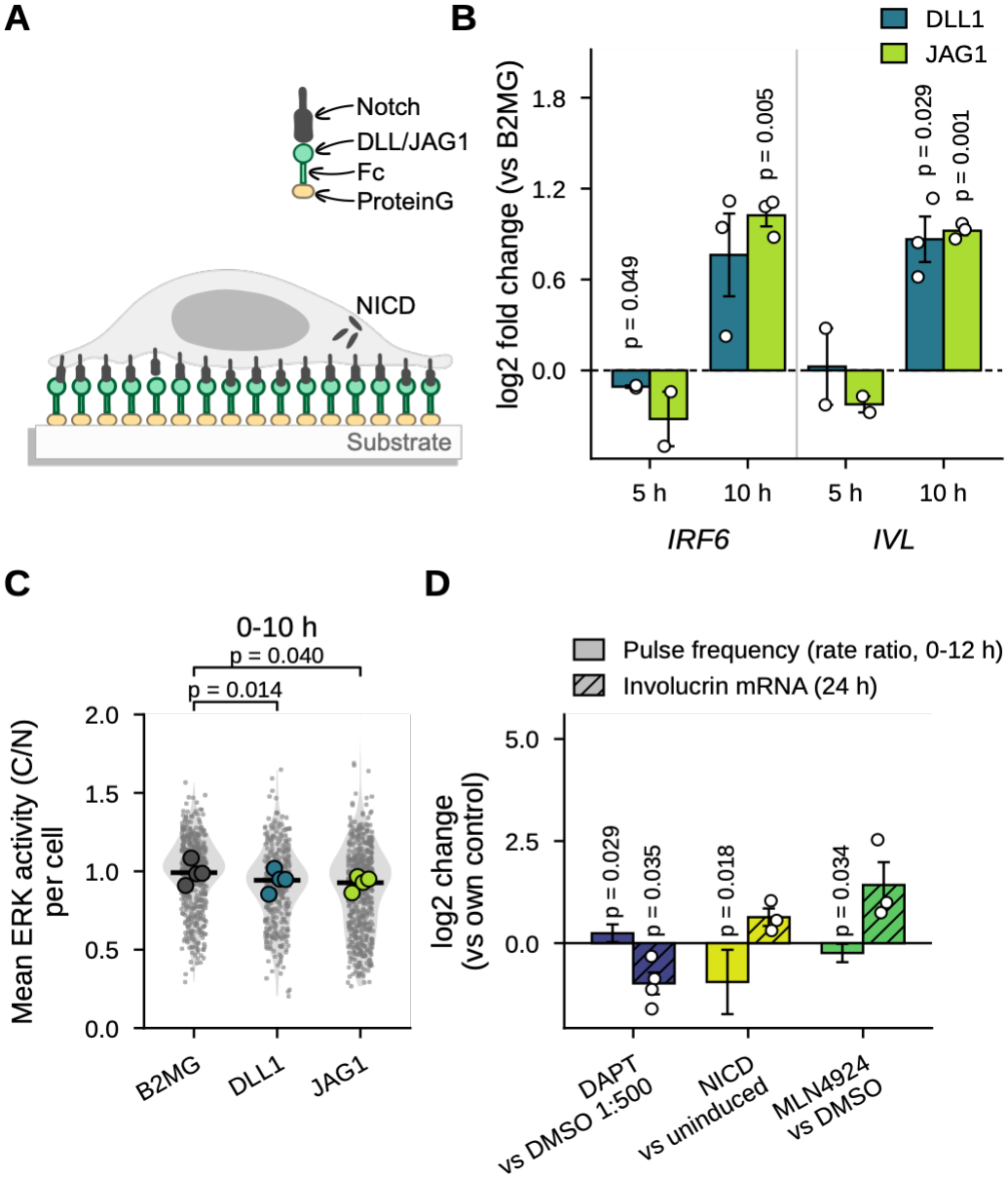
Immobilized Notch ligands lower ERK activity. **(A)** Schematic: cells plated on B2MG (control), DLL1 or JAG1 coating. **(B)** qPCR for IRF6 and IVL mRNA 5 h and 10 h after plating on DLL1 or JAG1, as log2 fold change against the substrate-matched control (B2MG). Bars: mean across 2-3 independent experiments; error bars: SEM. P-values: t-test on ΔΔCt. **(C)** Mean ERK activity (C/N) per cell over 0-10 h on each substrate. Small points: cells; large points: replicate means; the line: mean of the replicate means. P-values: a paired t-test on replicate means, ligand against B2MG, Holm-adjusted across the two ligands. (n=1518 cells, 4 independent experiments). **(D)** Pulse frequency and involucrin expression for each perturbation, each against its own control: DAPT against DMSO 1:500, NICD against uninduced cells, and MLN4924 against DMSO. Plain bars: pulse frequency of pulsing cells as a log2 rate ratio from the zero-truncated negative binomial GLMM (Observation hours as exposure, replicate as a random effect). Error bars: ±1.96 SE (Wald 95% CI). Hatched bars: involucrin mRNA as log2 fold change (−ΔΔCt), mean ± SEM across independent qPCR experiments, with one open point per experiment. Pulse frequency comes from 0–12 h movies, which for NICD arm corresponds to 48–60 h after 4-OHT induction. IVL mRNA was measured at 24 h for the DAPT and MLN4924 arms and at 72 h for the NICD arm. The two bars in a group therefore come from different time points and experiments. Vehicles differ between arms, so each arm is compared only with its own control. p-values are those reported in the source panels (Figs. 2D, 3D, 3F, S3A, S4A and S5A). The relationship across perturbations was not tested. In B–D, p-values are shown when p < 0.05.

Together, these results show that presentation of immobilized DLL1 or JAG1 is sufficient to reduce mean ERK activity.

### ERK pulse frequency correlates with the differentiation response to Notch

To correlate ERK dynamics with differentiation, the Notch-induced changes in pulse frequency and IVL levels were calculated relative to their respective controls (Fig. 5D). Notch inhibition increased pulse frequency and decreased IVL levels, whereas NICD induction and MLN4924 treatment reduced pulse frequency and increased IVL levels. Across all three perturbations, therefore, pulse frequency and IVL changed in opposite directions.

Taken together, our results show that Notch restrains ERK pulse frequency, ERK activity maintains DLL1 and JAG1 expression, and the Notch ligands reduce ERK activity in receiving cells. We thus propose a model in which these three relationships form a loop whereby the ERK activity of a cell sets the Notch ligand level, which in turn acts back on the ERK activity of the receiving cell. The accompanying inverse relationship between pulse frequency and IVL (Fig. 5D) suggests that lower pulse frequency accompanies commitment to differentiation (Hiratsuka et al., 2020).

## Discussion

In this study, we combined live imaging of ERK activity with perturbations of Notch signaling in primary human keratinocytes. Our results show that Notch inhibition increased ERK pulse frequency, while two independent perturbations that increase NICD levels reduced it. Conversely, ERK activity was required to maintain expression of the Notch ligands JAG1 and DLL1. Exposure to immobilized JAG1 or DLL1 lowered mean ERK activity. Different Notch inputs change different features of ERK activity: perturbations of the pathway downstream of ligand binding change ERK pulse frequency, whereas ligand presentation changes mean ERK activity. These results indicate that Notch and ERK are reciprocally coupled in primary human keratinocytes.

Notch signaling induces keratinocyte differentiation. We observed an expected decrease (DAPT treatment) and an expected increase (MLN4924 treatment) in differentiation upon Notch perturbations. The change in ERK activity was observed within the first 13 hours after treatment (for DAPT and MLN4924), whereas the differentiation markers were measured at 24 h. In human keratinocytes, Delta1 presented by stem cells drives differentiation of neighboring cells over days rather than hours, with no difference detectable up to 5 days of exposure (Lowell et al., 2000). The effect on ERK frequency therefore arises before differentiation, suggesting direct crosstalk between the Notch and ERK pathways.

Several mechanisms could account for this crosstalk. In C. elegans, LIN-12/Notch induces the MAP kinase phosphatase LIP-1 (Berset et al., 2001; Lee et al., 2006). In mouse myoblasts, Notch induces the phosphatase MKP-1 (DUSP1); its target there is p38 (Kondoh et al., 2007) which mediates keratinocyte differentiation (Connelly et al., 2011). In human keratinocytes, a network of protein phosphatases controls commitment to differentiation (Mishra et al., 2017). Notch inhibition reduced the expression of DUSP6, and Notch activation increased the expression of DUSP10. Assigning ERK activity changes to specific phosphatases is not straightforward since the phosphatase overexpression and knockdowns do not produce reciprocal phenotypes: DUSP6 overexpression reduces ERK activity pulses, yet its knockdown does not increase pulsing. DUSP10, on the other hand, reduces ERK activity upon overexpression and increases it upon knockdown (Hiratsuka et al., 2020). Additionally, phosphatase activity is regulated both transcriptionally and post-translationally; therefore, transcript abundance might not reflect the actual activity.

Negative regulation could also operate upstream of ERK. In primary human keratinocytes, PTPRK dephosphorylates EGFR and thus limits downstream signaling (Xu et al., 2005). Furthermore, Jagged1 induces PTPRK, whereas DAPT-mediated inhibition reduces it (Xu et al., 2015). A change in receptor phosphorylation could alter ERK pulse frequency and amplitude. Systematic knockdown of the phosphatases in combination with live imaging of ERK dynamics, with the phosphatase proteins measured alongside the transcripts, could identify which members mediate the effect on pulse frequency.

ERK signaling maintains Jagged1 in squamous carcinoma cells (Zeng et al., 2005; Li et al., 2022). Our results show that this regulation also operates in untransformed human keratinocytes. MEK inhibition reduced JAG1 expression levels before a detectable increase in IVL expression, indicating that loss of ligands precedes the differentiation program (Fig. 4B). The two ligands differed in their expression kinetics. JAG1 reduction was much more pronounced at 6 h before IVL levels increased (4.3-fold), and it slightly recovered by 24 h (2.2-fold). DLL1 reduction was 1.8-fold at both time points, although it only reached significance at 24 h. MEK inhibition also increased NOTCH1 and NOTCH3 levels, consistent with the suppression of NOTCH1 transcription by EGFR signaling (Kolev et al., 2008). Thus, ERK maintains Notch ligands in primary human keratinocytes and restrains NOTCH1 and NOTCH3.

Exposure to immobilized DLL1 or JAG1 induced IRF6 and IVL and lowered ERK activity. In contrast, Negri et al. (2019) reported that immobilized DLL1 did not trigger differentiation. Our experimental conditions did not include use of DAPT during the dissociation, and therefore the cells in all conditions likely carried some pre-activated Notch, which might explain the effect of DLL1. The decrease in ERK activity that we observed upon ligand presentation might also result from incomplete spreading of the cells on ligand-coated islands. The inverse relationship between pulse frequency and IVL expression (Fig. 5D) is a correlation across perturbations. Each perturbation acts on Notch or on ERK, both of which regulate differentiation through routes other than ERK pulsing; therefore, differentiation could change without any involvement of pulse frequency. Our measurements of Notch ligand expression on MEK inhibition are at the transcript level, and JAG1 protein tended to decrease without reaching significance. JAG1 immunostaining was also quantified in colonies (Fig. S6D-E), not in single cells. An average difference between colonies could mask heterogeneity between neighboring cells. Staining for the ligands after live ERK imaging, and tracking each cell back to its own activity trace, would show whether ligand expression is asymmetric within a colony and whether that asymmetry is lost upon ERK inhibition.

## Conclusion

Taken together, our results indicate a reciprocal loop in which ERK maintains Notch ligand expression and Notch restrains the ERK pulse frequency. In human epidermis, DLL1 and Jagged ligands are enriched in the basal stem cell states, whereas the Notch receptors are enriched in the differentiation transition states (Negri et al., 2023). This loop could link the ligand-presenting and signal-receiving states in the basal epidermis. Whether ERK pulse frequency instructs commitment or only accompanies it remains an open question, and delivering defined ERK pulses in cells with and without Notch input would distinguish between the two scenarios. The dynamics of Notch activation are also encoded by frequency: in CHO-K1 cells expressing a chimeric Notch1 receptor, Dll1 drives discrete, frequency-modulated pulses of Notch activity, whereas Dll4 drives a sustained response, inducing different target genes downstream (Nandagopal et al., 2018). Imaging Notch activity alongside ERK would show whether the two pulse trains are coupled in time.

## Acknowledgement

We thank Jared Toettcher for sharing the ERK-KTR-BFP plasmid and Simon Broad for help establishing the cell culture. We thank Vladimír Beneš for guidance on qPCR standardization, and Jean-Karim Hériché and Aneta Koseska for advice on analyzing the pulse data. We are grateful to Timm Schroeder and Toru Hiratsuka for discussion and guidance. We acknowledge the Advanced Light Microscopy Facility (ALMF) at EMBL Heidelberg, and the EMBL Image Analysis and Data Management team, in particular Christian Tischer, for help setting up the StarDist–TrackMate pipeline. FMW gratefully acknowledges funding from EMBO. PG is the recipient of an Alexander von Humboldt Foundation Research Fellowship.

## Author contributions

Conceptualization: PG, FMW; data curation: PG, JS; formal analysis: PG, PM; investigation: PG, PM, JS; methodology: PG, JS; project administration: PG, FMW; resources: JS, FMW; software: PG; supervision: FMW; validation: PG, PM, JS; visualization: PG; writing – original draft: PG; writing, review and editing: PG, PM, JS, FMW.

## Competing interest statement

The authors declare no competing interests.

## Materials and Methods

### Cell culture, treatments and live imaging

Primary human keratinocytes isolated from neonatal foreskin (strains km, kq, ks, kb) were used at passages 4–10. They were cultured on a feeder layer of mitotically inactivated J2-3T3 fibroblasts. Mitotic inactivation was performed by 2-hour treatment with Mitomycin C, 4 *µ*g/ml, or by exposure to 60 Gy of X-ray irradiation using a CellRad benchtop X-ray irradiator (Precision X-Ray). Keratinocytes were cultured in complete FAD medium: 1 part Ham’s F12 and 3 parts DMEM, supplemented with 10^−4^ M adenine, 10% (v/v) FBS, 0.5 *µ*g/ml hydrocortisone, 5 *µ*g/ml insulin, 10^−10^ M cholera toxin, 10 ng/ml EGF, 100 IU/ml penicillin and 100 *µ*g/ml streptomycin (originally described by Rheinwald and Green, 1975; Allen-Hoffmann and Rheinwald, 1984). J2-3T3 cells were maintained in high-glucose DMEM with 10% (v/v) adult bovine serum, penicillin, and streptomycin, and used at passages 4–12. For experiments, keratinocyte cultures were harvested at about 80% confluence. Feeders were removed with Versene (0.48 mM EDTA), and keratinocytes were detached with 0.05% trypsin in EDTA.

### Lentiviral particle production and transduction

Lentiviral particles were generated by transient transfection of HEK293T cells using jetPRIME transfection reagent. ERK kinase translocation reporter (ERK-KTR) fused to BFP (tagBFP) was combined with the psPAX2 packaging plasmid and the pMD2.G envelope plasmid. Successful transfection was verified by checking the BFP fluorescence using an Evident CKX53 wide-field epifluorescence microscope. Lentivirus-containing culture supernatant was collected at 48 h post-transfection, centrifuged at 300g for 3 min, and filtered through a 0.45 μm syringe filter to remove cellular debris. Lentiviral particles were concentrated by adding one volume of Lenti-X Concentrator to 3x volumes of filtered supernatant and incubated overnight at 4 °C. Concentrated lentiviral particles were centrifuged at 1500g for 45 min. The pellet was resuspended in FAD, snap-frozen on dry ice, and stored at −70 °C until use. For transducing keratinocytes, the cells were cultured in T25 flasks containing mitotically inactivated J2-3T3 cells until formation of small keratinocyte colonies (Approximately 10 cells). Before transduction, inactivated J2-3T3 cells were removed using EDTA as described previously, and 200 *µ*L of lentiviral particles were added along with polybrene (5 μg/mL). The cells were incubated in this medium for 6 hours, after which fresh FAD was added. Expression of the ERK-KTR-BFP reporter was assessed 48–72 h after transduction. The cells were passaged twice before use in experiments.

### Retroviral infection using AM12 packaging cells

Keratinocytes were seeded on a mixture of mitotically inactivated J2-3T3 fibroblasts and AM12 packaging cells containing the Notch1-Intracellular domain-Estrogen receptor construct (Estrach et al., 2006) containing virus (1:2 ratio) and allowed to grow for 2 days. The mitotically inactivated cells were removed by EDTA. The keratinocytes were then seeded onto mitotically inactivated, puromycin-resistant J2-3T3 fibroblasts and selected for puromycin-resistant cells for 2-4 days by adding 2 *µ*g/ml puromycin to the FAD medium. Notch was activated with the 4-hydroxytamoxifen (4-OHT)-inducible NICD-ER construct. NICD was induced with 4-OHT (10 *µ*M) for 48 h before imaging, and live imaging was performed 48–60 h after the start of induction.

### Drug treatments

Cells were treated with DAPT (20 *µ*M, 10 mM stock in DMSO, used by diluting as 1:500), PD0325901 (0.5 *µ*M, 10 mM stock in DMSO, 1:20000), MLN4924 (0.5 *µ*M, 10 mM stock in DMSO, 1:20000), or 4-hydroxytamoxifen (10 *µ*M, stock in ethanol: isopropanol 95:5). Each arm was compared only with its own vehicle control at the matched dilution (DMSO 1:500 for DAPT; DMSO 1:20000 for PD0325901 and MLN4924; ethanol:isopropanol for 4-OHT).

### Preparation of ligand-coated substrates

Ligand-coated substrates (Figs. 5 and S7) were prepared as described by Negri et al. (2019). 10-well plates (Cellvis) were coated overnight at room temperature with recombinant protein G (4 *µ*g/cm^2^) and human fibronectin (4 *µ*g/cm^2^) in PBS, washed three times with PBS, and blocked with 1% (w/v) BSA in PBS for 1 h. They were then incubated for 4 h at room temperature with Fc-tagged Delta-like-1 (DLL1) (Adipogen Life Science) or Jagged1 (JAG1) (R&D Systems), or with an antibody against the β2-microglobulin subunit of the human major histocompatibility complex (B2MG; Abcam) as the control, each at 2.5 *µ*g/cm^2^ in 0.1% (w/v) BSA in Hanks Balanced Salt Solution (HBSS), and washed three times with HBSS. Substrates were prepared fresh for each experiment. Cells were seeded directly in complete FAD, so that baseline ERK activity matched that in the other experiments.

### Time-lapse imaging

Time-lapse images were acquired every 6 min on one of two microscopes: a Nikon CSU-W1 SoRa spinning-disk confocal microscope equipped with a CSU-W1 confocal scanner (CSUW1-TS 2D 50/SoRa; 50 μm pinhole) with a CFI Apo LWD Lambda S 20×/0.95 NA water-immersion objective and a Hamamatsu ORCA-Fusion sCMOS camera (C14440-20UP; pixel size 0.33 *µ*m), or an Evident FV3000 laser-scanning confocal with a UPLSAPO20X 20×/0.75 NA air objective (pixel size 0.795 *µ*m). Both microscopes were equipped with an environmental chamber at 37 °C and 5% CO2. ERK-KTR-BFP (tagBFP) was excited at 405 nm and BioTracker 650 at 640 nm. At each time point a z-stack was acquired at 2 *µ*m steps and averaged over z to give one plane per channel for analysis.

In all drug arms, the drug was added together with BioTracker 650 (1:1000) within one hour before the start of imaging. Therefore, imaging time 0–12 h corresponds to up to 1–13 h of treatment. Times given in the figures are times from the start of imaging. The validation panel in Fig. 1F uses 10 mins after the start of imaging, which is within one hour of MEK1/2 inhibition. The PD0325901 and DMSO recordings in Fig. 4A were analyzed for up to 22 h (frames 0–220). Each dated imaging experiment was one biological replicate. All conditions imaged in one experiment share its replicate number, which pairs control and treatment in the statistics.

For the cell spreading experiments, glass-bottom 8-well slides were coated with human fibronectin (4 *µ*g/cm^2^) in PBS for 2 hours at 37 °C and washed three times with PBS. Keratinocytes were seeded, and imaging was started immediately. For the ligand-coated substrates, cells were likewise seeded in medium with BioTracker 650 (1:1000), and imaging was started immediately. The first 2 h of these recordings were left out of the pulse analysis (shaded in Fig. S7A).

### Nuclear tracking and ERK activity quantification

Image analysis was performed on BARD, a virtual desktop platform for cloud-based analysis of biological images (Sun and Hériché, 2026). Nuclei were segmented and tracked in TrackMate (Fiji) version 7, using StarDist for nuclei detection. Tracks were corrected manually in TrackMate version 8. Since BioTracker 650 marks all nuclei, feeder nuclei were manually removed from the tracks (identified by lack of ERK-KTR-BFP expression). Divisions were marked manually. Since the nuclear envelope breaks down during mitosis, a 3 h window around each marked division (2 h before and 1 h after) was left out of the mean ERK and pulse analysis. TrackMate label images (one label per spot) were used to build two masks per nucleus in each frame (Python, scikit-image). The nucleus was eroded by 2 px (Nikon) or 1 px (FV3000), so that edge pixels mixing nuclear and cytoplasmic signal were not measured. Erosion and ring sizes were set in pixels per microscope to span comparable physical distances (nuclear erosion 0.66 *µ*m and ring 1.3–2.6 *µ*m on the Nikon; nuclear erosion 0.80 *µ*m and ring 1.6–3.2 *µ*m on the FV3000), and the equivalence of the resulting measurements was checked by comparing the MEK-inhibited persistence distributions between microscopes (Fig. 1G). Each nucleus was eroded on its own, so that touching nuclei did not erode into each other. Every background pixel was assigned to its nearest nucleus by a Euclidean distance transform, so that rings of neighboring cells never overlapped. ERK activity was the mean KTR intensity in the cytoplasmic ring divided by the mean KTR intensity in the eroded nucleus (C/N ratio). High C/N corresponds to active ERK, because the phosphorylated reporter is exported from the nucleus. No background subtraction was applied before the ratio was calculated.

### ERK pulse detection and pulse metrics

Peak detection was carried out by topological persistence. In each continuous piece of each lineage, every local maximum was assigned a topological persistence. A peak’s persistence is its height minus the level at which it merges into a taller peak (its topological prominence). The tallest peak of a piece never merges. Peaks within 3 frames (18 min) of either end of a piece were discarded, because a trace cut off mid-rise cannot be distinguished from a real maximum.

The pulse threshold was calculated from MEK-inhibited cells. In the MEK-inhibited condition, any peaks detected were considered noise. Persistence of all peaks in the MEK1/2 inhibited background (both microscopes pooled) was log-normally distributed. A Gaussian curve was fitted to log10(persistence), and the threshold was set at 10^(mean + 2 SD) (Fig. 1G). A peak with persistence at or above the threshold was called a pulse. The threshold used in all analyses was 0.151 C/N units. Each microscope’s distribution in the MEK1/2 inhibited background and its own threshold were compared with the pooled fit (two-sample KS D) to check that pooling was justified (Fig. 1G). Peaks per cell-hour before and after thresholding, in DMSO and MEK1/2 inhibited backgrounds, are shown in Fig. S2A.

### Behavior classes

Each cell was given one of four classes (Figs. 1H, S2D, S3G, S4H, S5I) from its pulse frequency and its median C/N relative to a reference level (determined from the respective control).

Frequent pulsing: pulse frequency at or above the 75th percentile of the pulsing cells in the respective control. Sparse pulsing: every other pulsing cell. Sustained high: relative median ERK at or above the 90th percentile of the reference cells, and not a frequent pulser. Non-pulsing: cells with no pulse (Fig. S2D).

The reference level (median C/N) and the 75th percentiles were computed separately for each microscope. For Fig. 1H, the reference cells were the DMSO cells. For each control–treatment comparison (Figs. S2D, S3G, S4H, S5I), the cut-offs came from the control cells of that comparison and were applied unchanged to the treated cells, so that a class means the same in both conditions and the treated fractions can rise or fall.

### ERK activity measures and cell divisions

Time courses of mean ERK activity (Figs. S3D, S4D, S5C, S7A) show the mean of the replicate curves (each point is the mean C/N over that replicate’s cells per frame) ± SD across replicates. For comparison across specific time windows, each cell’s mean C/N was taken in a window, and a cell was used only if it had at least 60% of frames in the time window. Windows were 0–12 h (Figs. 2C, 3C, S5D), 5.5–6.5 and 21–22 h (Fig. 4A), and 0–10 h (Fig. 5C). Mean ERK activity in Fig. 1F was each cell’s mean C/N over the first 10 minutes of imaging.

Divisions were marked manually using a yellow-colored spot. For the time course (Fig. S1A), divisions were counted in 1 h bins over 0–12 h and expressed per 100 tracked cells (100 × divisions / mean number of tracked spots per frame in the bin). The trend was a negative binomial regression of the bin count on time with log(cells) as an offset, fitted per experiment; its rate ratio per hour was tested with a one-sample t-test of the per-experiment log rate ratios against 0 (n = 11 experiments). Division ratio (Figs. S3C, S4C, S5G) was calculated as divisions divided by unique tracks per experiment and treatment.

For analysis of cell spreading, ERK-KTR was tracked as described previously. Whole cells were tracked in TrackMate in a second pass using ‘Thresholding detector,’ and the threshold was manually adjusted to cover the cell cytoplasm as marked by BFP fluorescence (ERK-KTR-BFP). In each frame, a nucleus and a cell were paired when their centers were mutual nearest neighbors (Euclidean distance between the nucleus position and the cell centroid), and a nucleus track and a cell track were linked when they were paired in at least 50% of their shared frames. We then asked whether changes in ERK and changes in cell area go together, and with what delay (lag correlation). The frame-to-frame percentage change in ERK and in cell area was compared at delays from −5 to +5 frames (−30 to +30 min), in cells whose area changed 1.5- to 2-fold over the movie (after smoothing with a 3-frame running median). For each cell and delay with at least 10 data pairs, the correlation was computed (Pearson r) and then averaged over cells, with a 95% confidence interval from 1,000 resamples of whole tracks (bootstrap). As a control, each cell’s ERK change was paired with the area change of a randomly chosen cell from the same experiment, 500 times. Fig. S1E compares each cell’s correlation at zero delay with its own shuffled control (paired Wilcoxon signed-rank test).

### Immunofluorescence

2- to 3-day-old colonies were fixed 24 h after treatment with 4% paraformaldehyde (PFA) for 15 minutes, permeabilized with 0.3% (v/v) NP-40 in PBS, and blocked for 1 h at room temperature in 10% (v/v) donor bovine serum (DBS) in PBS. Primary antibodies were diluted in blocking buffer and incubated with the samples overnight at 4 °C. The following day, samples were washed three times with PBS and incubated for 1 h at room temperature with the appropriate secondary antibodies and DAPI (1:500).

The primary antibodies used were anti-keratin 14 (chicken; 1:2000), SY7 anti-involucrin (mouse; 1:500), anti-transglutaminase1 (rabbit; 1:1000), and E-12 anti-jagged1 (mouse; 1:500). The secondary antibodies used were goat anti-mouse IgG (H+L) Alexa Fluor 488, goat anti-rabbit IgG (H+L) Alexa Fluor 568, and donkey anti-chicken IgY (H+L) Alexa Fluor 647. All the secondary antibodies were used at a dilution of 1:1000.

### Fixed-cell imaging

24-well plates containing colonies stained for involucrin and TGM1 were imaged on an ImageXpress Micro (IXM; Molecular Devices) imaging system. Images were acquired using a Nikon CFI Plan Apo Lambda 10×/0.45 NA. Image analysis was done with Fiji macros.

### Analysis of transglutaminase-positive or involucrin-positive area

Sites of each well were placed edge to edge at their grid positions to form one montage per channel. Wells with missing or duplicated sites were skipped. Every montage was binned 12-fold in x and y (mean of each 12 × 12 block), the same for every image. Colonies were identified in the K14 channel: the image was smoothed (Gaussian blur, σ = 2 binned px), automatically thresholded per image (Li method), and objects smaller than 100 binned px^2^ and colonies touching the image edge were excluded. Each marker channel had one global threshold per plate: the pooled mean + 2 SD of its pixel values across all montages of that plate. For each colony, the mean marker intensity and the percentage of colony area above the marker’s threshold were measured. Colonies larger than 6000 binned px were removed as merged colonies and clumps. This cut-off lies above the usual outlier limit (Tukey upper fence, Q3 + 1.5 × IQR) of log10 colony size on every plate, and it removed 0.7% of colonies. The fraction removed did not differ between treatment and control (paired t-test across plates, p ≥ 0.16 for each arm), and the log2 fold changes were similar for any cut-off from 2000 px to none. Colonies were then summarized per well (area-weighted mean intensity; percentage of colony area above threshold) and wells per plate (mean of wells); each plate was one biological replicate. Values were expressed relative to the mean of that plate’s DMSO wells, and treatment was tested against DMSO with a one-sample t-test of the plate means’ log2 fold change (Figs. S3B, S4B and S6B).

### Analysis of Jagged1 intensity and Jagged1-positive area of colonies

A Fiji macro made a colony mask from the Keratin14 channel (maximum projection, Gaussian blur σ = 2, Li threshold, holes filled, colonies touching the image removed). JAG1 was measured on the sum projection. A single JAG1 threshold for the whole experiment was set by Otsu’s method on the pooled histogram of colony pixels from all DMSO and PD0325901 (MEK1/2 inhibition) images. Per colony, the mean JAG1 intensity of the JAG1-positive pixels was used. Colonies were averaged per replicate and treatment. MEK inhibition (MEKi) and DMSO were compared by a one-sample t-test of log2(MEKi/DMSO) of the replicate means, for intensity (Fig. S6D) and JAG1-positive area (Fig. S6E).

### RT-qPCR

Total RNA was isolated with the RNeasy kit (Qiagen), and cDNA was synthesized with the QuantiTect Reverse Transcription kit (Qiagen). 250 ng of total RNA was used as input for reverse transcription. qPCR was run on a CFX384 Real-Time System (Bio-Rad) using either gene-specific primers with Fast SYBR Green Master Mix (Life Technologies) or TaqMan Fast Universal PCR Master Mix (2×) with commercially available TaqMan assays (Thermo Fisher Scientific), according to the manufacturer’s instructions (Negri et al., 2019). Primer sequences and TaqMan assay IDs are listed in Supplementary Tables S1 and S2.

Technical replicates were averaged per sample and gene, and wells with Ct ≥ 40 were treated as undetected. Expression was normalized to GAPDH (dCt = target Ct − reference Ct). For each independent experiment, log2 fold change = −ddCt = −(dCt treated − dCt control). Bars show the mean −ddCt across experiments ± SEM, with one point per experiment. p values are from a one-sample t-test of ddCt against 0 across experiments (equivalent to a paired t-test of dCt), with the experiment as the unit.

DESeq2 log2 fold changes ± lfcSE for NEDD8 inhibition with MLN4924 for 16 h vs vehicle, at day 3 of differentiation, were taken from Winge et al. 2026 (Fig. S4G). Genes with padj < 0.05 are marked.

### Statistical analysis

Cells and colonies are shown in the Figs., but the tests compare experiments. Where a model uses every cell, it also includes the experiment (as a random effect), so a treatment effect counts only if it holds up across experiments, not only across many cells. The exceptions are the pooled chi-square under the class panels, the pulse rate over time (experiment as a fixed effect), and Fig. S1E, all described below. All tests were two-sided, with significance at p < 0.05 (α = 0.05). When two treatments were compared with the same control (DLL1 and JAG1 against B2MG), p-values were corrected for the two comparisons (Holm adjustment for multiple comparisons). P-values are drawn on the Figs. only when below 0.05. Analyses used Python 3 (SciPy, statsmodels 0.14.2) and R 4.3.3 (glmmTMB 1.1.8).

#### Plots

Per-cell panels show a violin of all cells, each cell as a small point, and the replicate (experiment) means as large points. The horizontal line marks the mean of all cells in Fig. 1F, and the mean of the replicate means in Figs. 2, 3, 4A, 5C, S5, S6 and S7. Bar plots (qPCR, divisions, class fractions) show the mean of replicates ± SEM with one point per replicate.

#### Pulse frequency (Figs. 2D, 3D, 3F, 5D, S7B)

For each pulsing cell, we counted its pulses and the hours in which a pulse could have been detected (observation hours). The counts were analyzed with a negative binomial mixed model (generalized linear mixed model, GLMM; glmmTMB, family truncated_nbinom2), one model per comparison: PulseCount ∼ treatment + offset(log observation hours) + (1 + treatment | experiment).

The model estimates the pulse rate (pulses per hour) in control and treated cells. It allows each experiment to have its own baseline rate (random intercept) and its own size of treatment effect (random treatment slope). The treatment effect is therefore tested against how much it varies between experiments. The negative binomial allows for some cells pulsing much more than others (over-dispersion). Because only pulsing cells were included, the model was zero-truncated. With only three independent experiments, the variation of the treatment effect between experiments sometimes could not be estimated (no convergence, non-positive-definite Hessian, or slope SD estimated at zero); an uncorrelated slope and then only the experiment-specific baseline (random intercept) were then fitted. If the counts varied no more than a Poisson process predicts (no over-dispersion), the simpler zero-truncated Poisson GLMM was used. The result is reported as a rate ratio (treated rate/control rate; exp(b) of the treatment coefficient) with its 95% confidence interval and p-value (Wald). Because p-values from such models are approximate with few experiments (asymptotic Wald tests), we also compared the experiment means directly with a paired t-test.

#### Mean peak persistence (Figs. 2E, 3E, S5F, S7C)

Each pulsing cell’s mean peak persistence was log-transformed and analyzed with a linear mixed model (LMM; statsmodels mixedlm, REML; log persistence ∼ treatment + (1 + treatment | experiment)).

Each experiment had its own baseline and its own size of treatment effect (random intercept and random treatment slope). Where the random treatment slope could not be estimated, only the baseline (random intercept) was kept. The result is reported as a fold change (treated / control; exp(b)) with its 95% confidence interval and p-value (Wald). In Fig. S7C, each ligand was compared with B2MG separately, and the two p-values were Holm-corrected.

#### ERK time windows, class fractions and divisions

For mean ERK in time windows (Figs. 2C, 3C, 4A, 5C, S5D), mean ERK activity in the first 10 minutes (Fig. 1F), the fraction of cells in each behavior class (Figs. S2D, S3G, S4H, S5I) and the division ratio (Figs. S3C, S4C, S5G), we first took one value per experiment and condition (the mean over that experiment’s cells, or its fraction; replicate-level summary). Treatment and control were then compared with a paired t-test, pairing the two conditions imaged in the same experiment. In Fig. 5C, p-values were Holm-corrected for the two ligands. The four classes were tested separately, because their fractions add up to 100% and so are not independent questions.

#### Overall class distribution (Figs. S3G, S4H, S5I)

Below each class panel, a chi-square test on the pooled cell counts asks whether the mix of classes differs between control and treatment (4 classes × 2 conditions, 3 degrees of freedom), and Cramér’s V gives the size of that shift (effect size; 0 = no shift). This test treats cells as independent, so it is labelled “pooled cells”. The per-class paired t-tests are the experiment-level tests.

#### Pulse rate over time (Figs. S3E, S4E, S5E)

Pulses were counted in 0.5 h bins for each experiment and condition and divided by the cell-hours observed in that bin (offset log(cell-hours)). A negative binomial regression was used to ask whether the pulse rate changed over time differently in treated and control cells (the time × treatment term, reported as a rate ratio per hour). Experiment was included as a fixed effect.

Statistical analysis of qPCR, immunofluorescence, the division time trend, and cell spreading is described in the respective sections above.

## Notes

### Competing Interest Statement

The authors have declared no competing interest.

