## Supplementary information: Figures S1-S7 and Tables S1-S2 for "Notch restrains ERK pulse frequency, and ERK maintains Notch ligands in primary human keratinocytes"

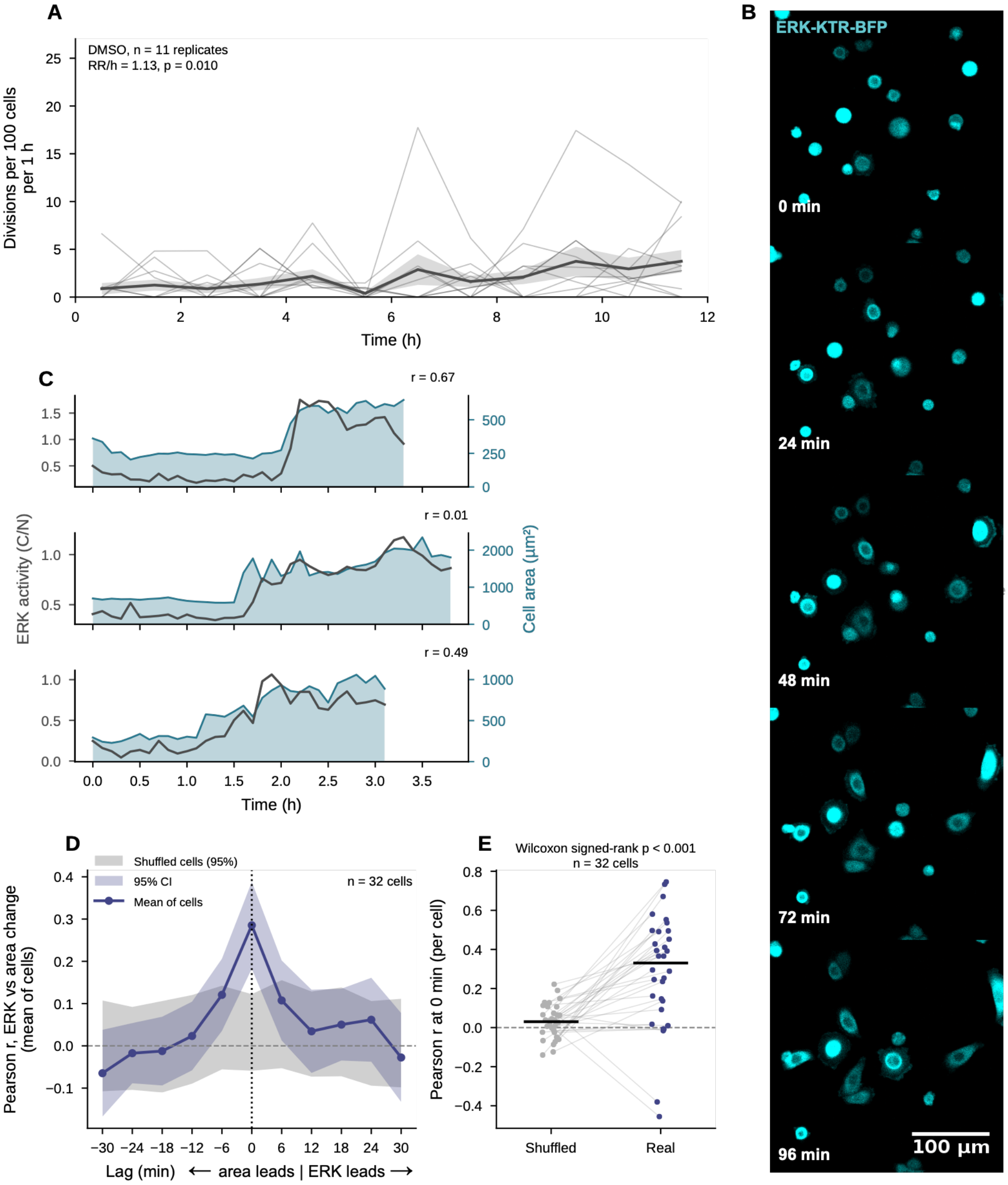


**Fig. S1. Cell division over time, and ERK activity and cell spreading in single cells.**
**(A)** Cell divisions per 100 tracked cells per hour (1 h bins) over 0 to 12 h in DMSO-treated cells. Divisions were counted from the manually marked division frame of each track. Thin lines: replicates; thick line and band: mean ± SEM of replicates. The rate ratio per hour (RR/h) is from a negative binomial regression of division counts on time, fitted per replicate with log(tracked cells) as an offset. p, one-sample t-test of the per-replicate log rate ratios against 0 (n = 11 experiments: all DMSO-treated recordings of this study were pooled). **(B)** Montage of the time-lapse images of a spreading cell showing the ERK-KTR-BFP. Time stamps in min; scale bar: 100 $\mu$m. **(C)** Three example cells: ERK activity (C/N, line, left axis) and cell area ($\mu m^2$, shaded, right axis) over time. **(D)** Cross-correlation between frame-to-frame percentage change in ERK activity and in cell area, at lags of −30 to +30 min (up to 5 frames). Positive lags: ERK change precedes area change; negative lags: area leads. Line: mean Pearson r over cells ± 95% CI; grey band, middle 95% of the mean r when each cell's ERK is paired with the area of another random cell from the same experiment (500 shuffles). Cells whose area changed 1.5- to 2-fold during the recording and that had at least 10 pairs at a lag were used. **(E)** Pearson r at lag 0 min for each cell (real) and the mean of its shuffled partners (shuffled); lines join each cell. p, paired Wilcoxon signed-rank test. n = 32 cells from 3 independent experiments.

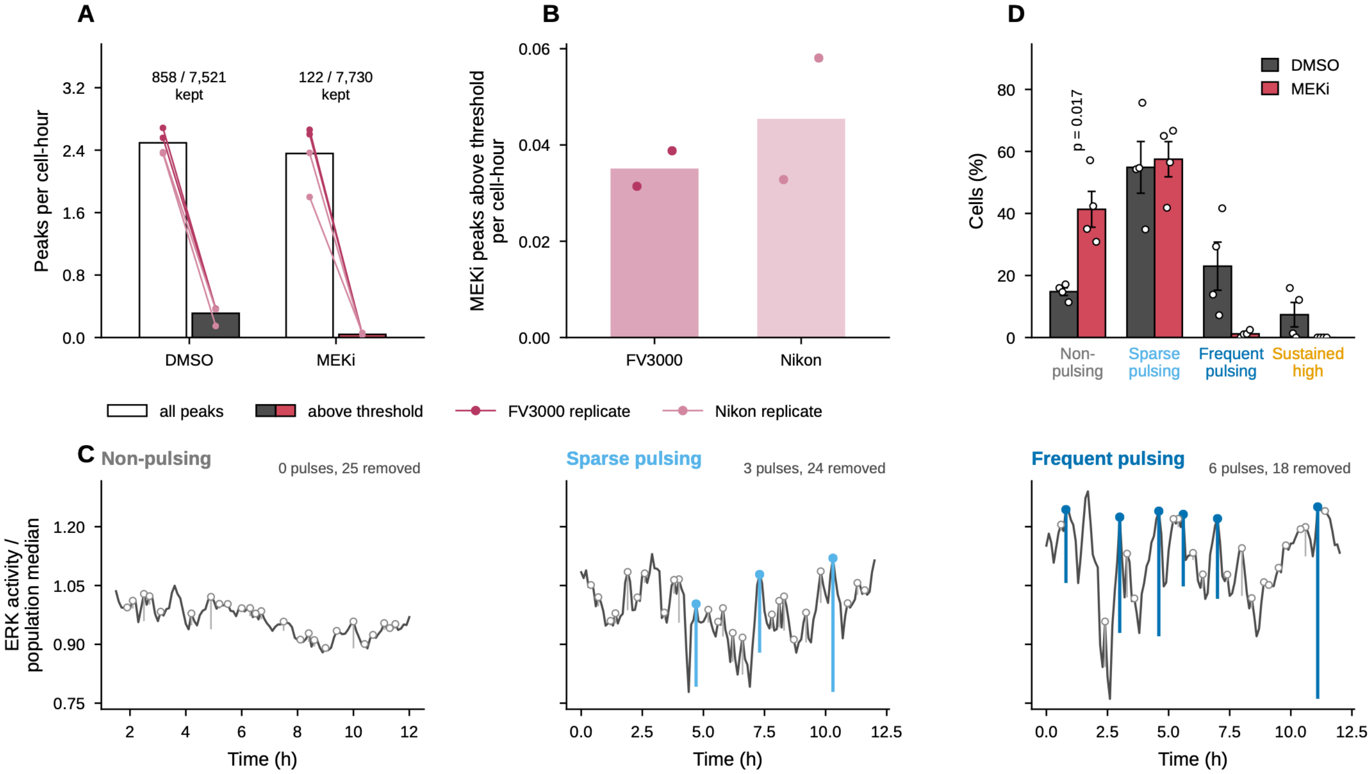


**Fig. S2: Setting the ERK pulse threshold from MEK-inhibited cells, and the behavior classes after MEK inhibition.** **(A)** Peaks per cell-hour before and after applying the pulse threshold (Fig. 1G), in DMSO and MEK inhibited cells. Lines join each replicate; numbers give peaks kept / total peaks. **(B)** Peaks remaining in MEK inhibited above the threshold per cell-hour, by microscope. Open bars: all peaks; filled bars: peaks above the threshold; bars show the replicate mean. Lines are colored by microscope. Bars: mean of replicates. Points: replicates. **(C)** Three example DMSO-treated control cells (non-pulsing, sparse pulsing, frequent pulsing; each the cell closest to its class median) with the threshold applied. ERK activity relative to the population median; filled markers: pulses retained; open markers: peaks removed by the threshold. Counts above each trace give pulses kept and peaks removed. **(D)** Share of DMSO and MEK inhibited cells in each behavior class (as in Fig. 1H). Bars: mean of replicate fractions; error bars: SEM; points: replicates. p-values: paired t-test on replicate fractions per class, shown when $< 0.05$.

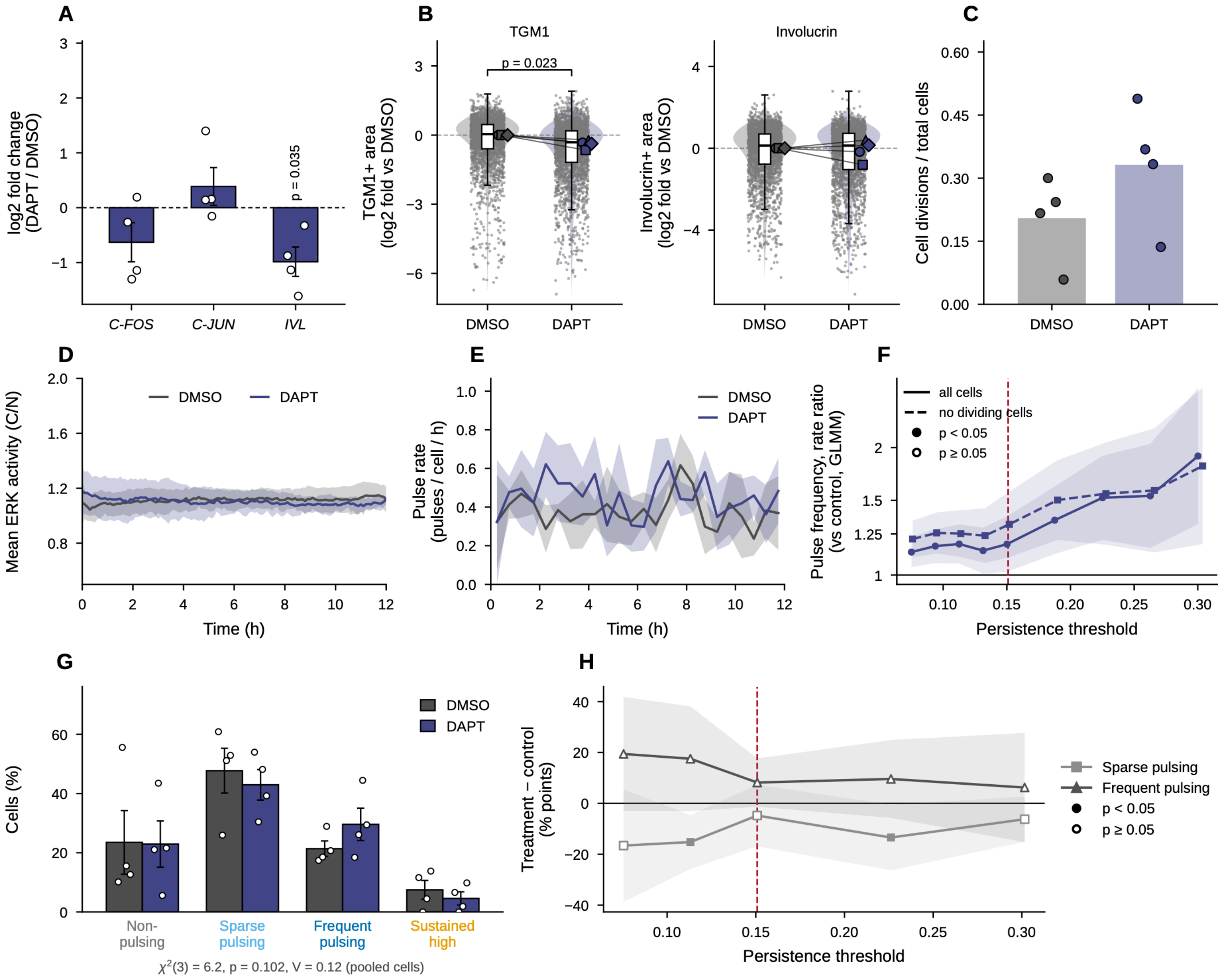


**Fig. S3: Effects of Notch inhibition (DAPT) on AP-1 and IVL gene expression, immunostaining of differentiation markers, cell division and ERK pulsing, and robustness to the pulse threshold and to cell division.** **(A)** RT-qPCR of the AP-1 genes c-FOS and c-JUN and the differentiation marker involucrin (IVL) in DAPT-treated (20 $\mu$M) cells, shown as log2 fold change over DMSO. Bars: mean; error bars: SEM; points: independent experiments (4). p-values: one-sample t-test of $\Delta\Delta$Ct across experiments. **(B)** TGM1 and involucrin staining of K14-positive colonies after 24 h of DAPT vs DMSO: positive colony area (percentage of colony area above the marker's threshold) as log2 fold change over the mean of the DMSO wells of the same plate. Colonies larger than 6000 pixels were excluded. Violins and grey points: colonies; large symbols: plate means (biological replicates, one shape per plate), joined across conditions. p-values: one-sample t-test of the log2 fold change of the plate means (4 plates). **(C)** Cell divisions per cell (divisions / tracked cells) during imaging. Points: replicates; bars: mean of replicates. p-value: paired t-test on replicates. **(D)** Mean ERK activity over 0–12 h in DMSO- and DAPT-treated cells: mean of the replicate curves ± SD across replicates (n = 432 cells, 4 independent replicates). The per-cell mean is in Fig. 2C. **(E)** Pulse rate (pulses per cell per hour, 0.5 h bins) over 0–12 h in DAPT vs DMSO, mean ± SEM across replicates. p-value: time × treatment interaction from a negative binomial model of pulse counts per bin, with log(cell-hours) as an offset and replicate as a fixed effect. **(F)** Effect of DAPT on pulse frequency across persistence thresholds (0.5 to 2 times the threshold of 0.151 derived from the MEK inhibited background, red dashed line), in all cells (solid line) and after excluding all cells that divided during imaging (dashed line). y-axis: rate ratio vs DMSO from a zero-truncated negative binomial GLMM of pulse counts in pulsing cells, with log observation hours as an offset and replicate as a random effect. Band: 95% CI; filled points: $p < 0.05$; open points: $p \geq 0.05$. **(G)** Share of DMSO- and DAPT-treated cells in each behavior class (as in Fig. 1H; cut-offs from DMSO cells). Bars: mean of replicate fractions; error bars: SEM; points: replicates. p: paired t-test on replicate fractions per class, shown when $p < 0.05$. Below the panel: $\chi^2$ test of the pooled class counts, with Cramér's V. **(H)** DAPT minus DMSO difference in the share of sparse- and frequent-pulsing cells (percentage points) across persistence thresholds (red dashed line: 0.151). Classes and cut-offs were recomputed at each threshold. Lines: mean of replicate differences; bands: 95% CI; filled points: $p < 0.05$ (paired t-test on replicate fractions).

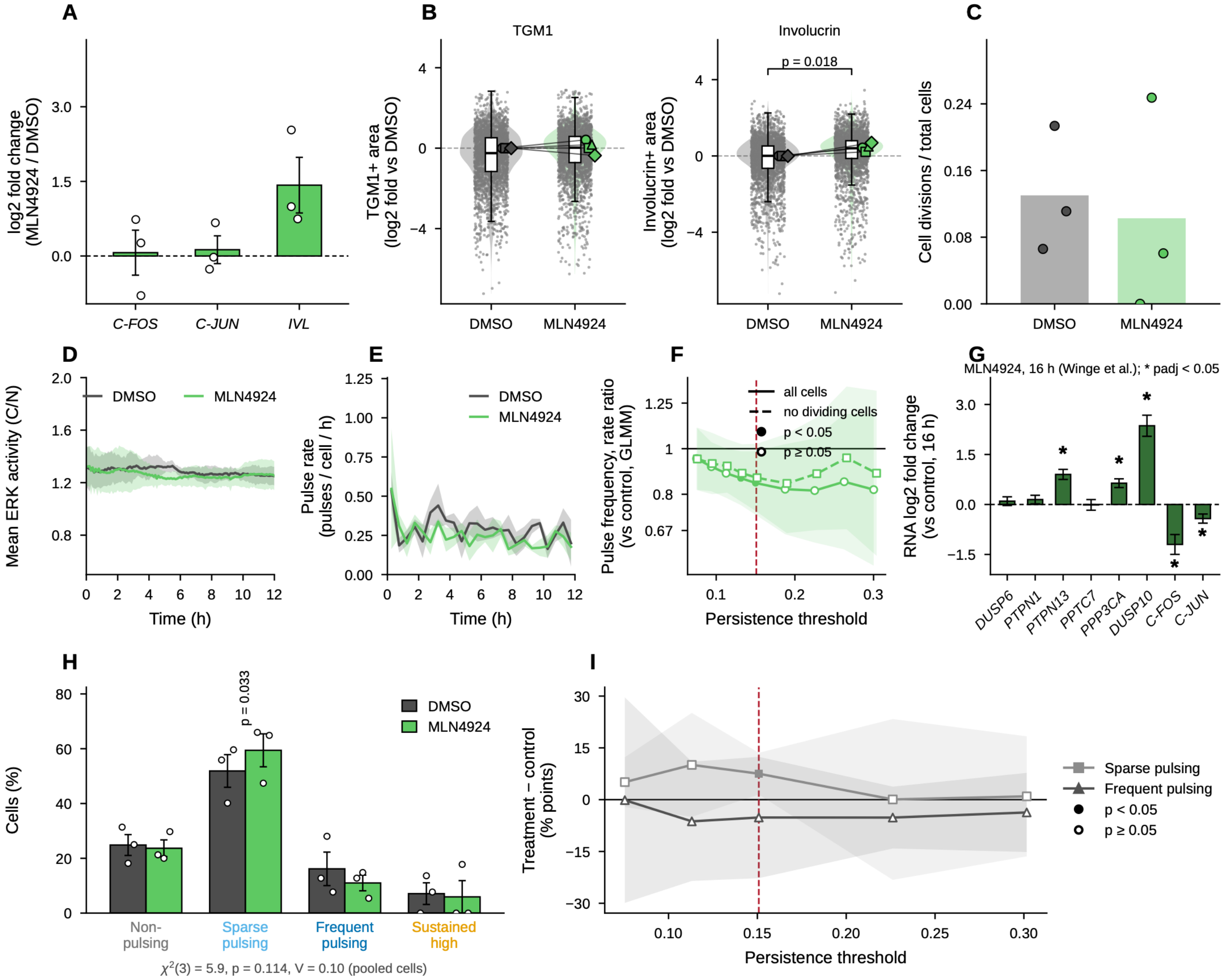


**Fig. S4: Effect of NEDD8 inhibition with MLN4924 on ERK signaling.** **(A)** RT-qPCR of the AP-1 genes c-FOS and c-JUN and of IVL in MLN4924- (0.5 $\mu$M) vs DMSO-treated cells after 24 h, as log2 fold change. Bars: mean; error bars: SEM; points: independent experiments. p: one-sample t-test of ΔΔCt across 3 independent experiments. IRF6 is in Fig. 3A. **(B)** TGM1 and involucrin staining of K14-positive colonies after 24 h of MLN4924 vs DMSO, shown and tested as in Fig. S3B (4 plates). **(C)** Cell divisions per cell per replicate. p, paired t-test. **(D)** Mean ERK activity over 0–12 h: mean of the replicate curves ± SD across replicates (n = 599 cells, 3 independent experiments). The per-cell mean is in Fig. 3C. **(E)** Pulse rate (pulses per cell per hour, 0.5 h bins) over 0–12 h in MLN4924 vs DMSO, mean ± SEM across replicates. p: time × treatment interaction from a negative binomial model of pulse counts per bin, with log(cell-hours) as an offset and replicate as a fixed effect. **(F)** Effect of MLN4924 on pulse frequency across persistence thresholds, shown and tested as in Fig. S3F. **(G)** Published RNA-seq of keratinocytes treated for 16 h with a NEDD8 inhibitor (Winge et al., 2026), showing the ERK phosphatases of Fig. 3G and the AP-1 genes FOS and JUN. DESeq2 log2 fold change ± SE vs control; *, adjusted $p < 0.05$. **(H)** Share of DMSO- and MLN4924-treated cells in each class, shown and tested as in Fig. S3G. **(I)** MLN4924 minus DMSO difference in the share of sparse- and frequent-pulsing cells across persistence thresholds, shown and tested as in Fig. S3H.

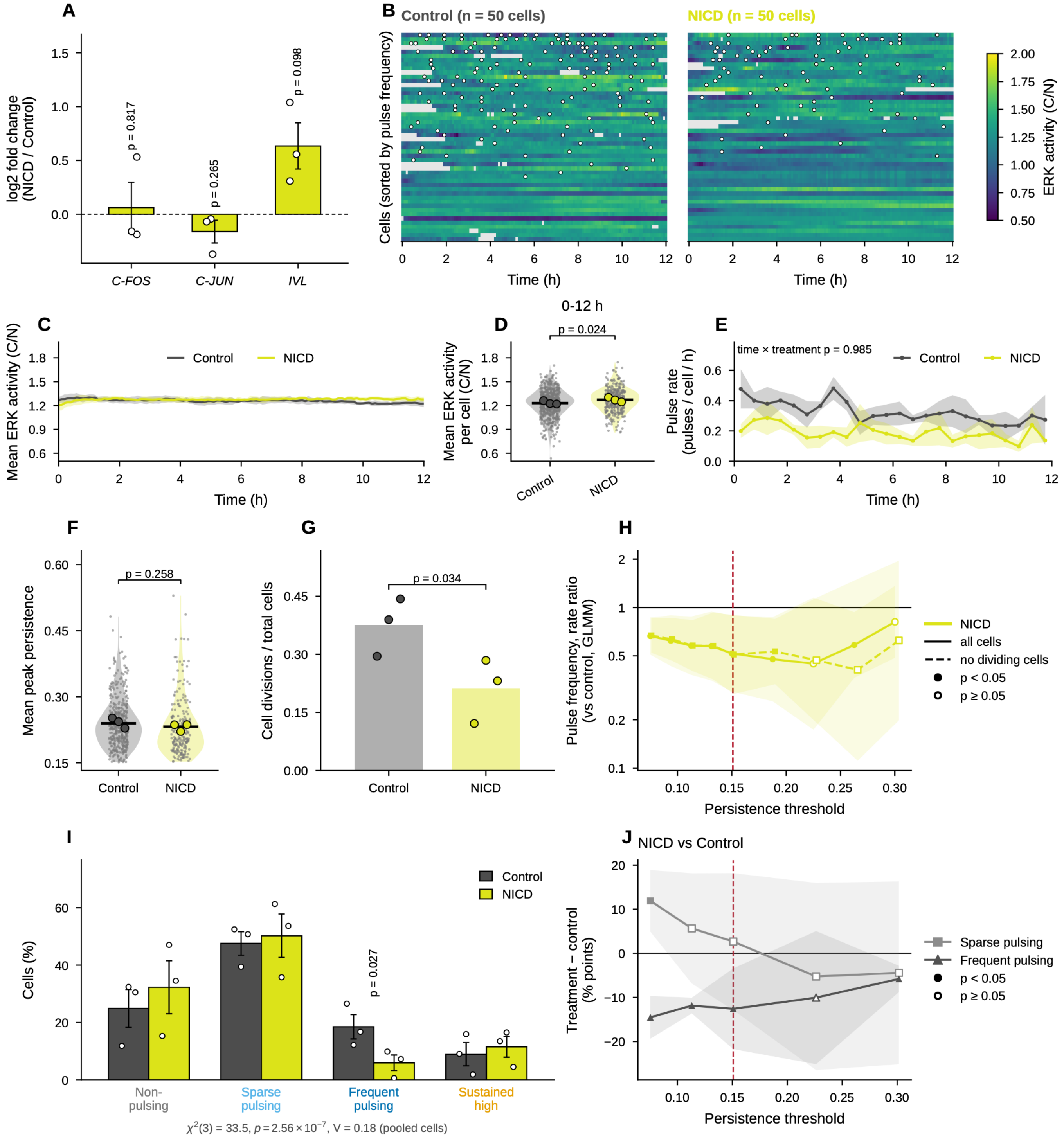


**Fig. S5: Effects of Notch activation (NICD) on AP-1 and IVL gene expression, ERK activity, cell division and ERK pulsing.** NICD-overexpressing cells induced with 4-OHT (10 $\mu$M) vs uninduced control **(A)** RT-qPCR of c-FOS, c-JUN and IVL after 72 h, as log2 fold change over control. Bars: mean; error bars: SEM; points: independent experiments (3). p-values: one-sample t-test of $\Delta\Delta$Ct across experiments. **(B)** Cells were imaged from 48 to 60 h after treatment with 4-OHT (10 $\mu$M) or vehicle, and time is given from the start of imaging. ERK activity (C/N) over 0–12 h, 50 cells per condition, shown as in Fig. 2B. White dots: pulses. **(C)** Mean ERK activity over time: mean of the replicate curves ± SD across replicates. **(D)** Mean ERK activity per cell over 0–12 h, shown and tested as in Fig. 2C. **(E)** Pulse rate (pulses per cell per hour, 0.5 h bins) over 0–12 h, (n = 963 cells, 3 independent experiments) tested as in Fig. S3E. **(F)** Mean peak persistence per pulsing cell; fold change and p from a linear mixed model of log(mean peak persistence) as in Fig. 2E. **(G)** Cell divisions per cell per replicate. p, paired t-test. **(H)** Effect of NICD on pulse frequency across persistence thresholds, shown and tested as in Fig. S3F; pulse frequency at the threshold used is in Fig. 3F. **(I)** Share of control and NICD cells in each class (cut-offs from control cells), shown and tested as in Fig. S3G. **(J)** NICD minus control difference in the share of sparse- and frequent-pulsing cells across persistence thresholds, shown and tested as in Fig. S3H. IRF6 and the ERK phosphatases are in Fig. 3A and 3G.

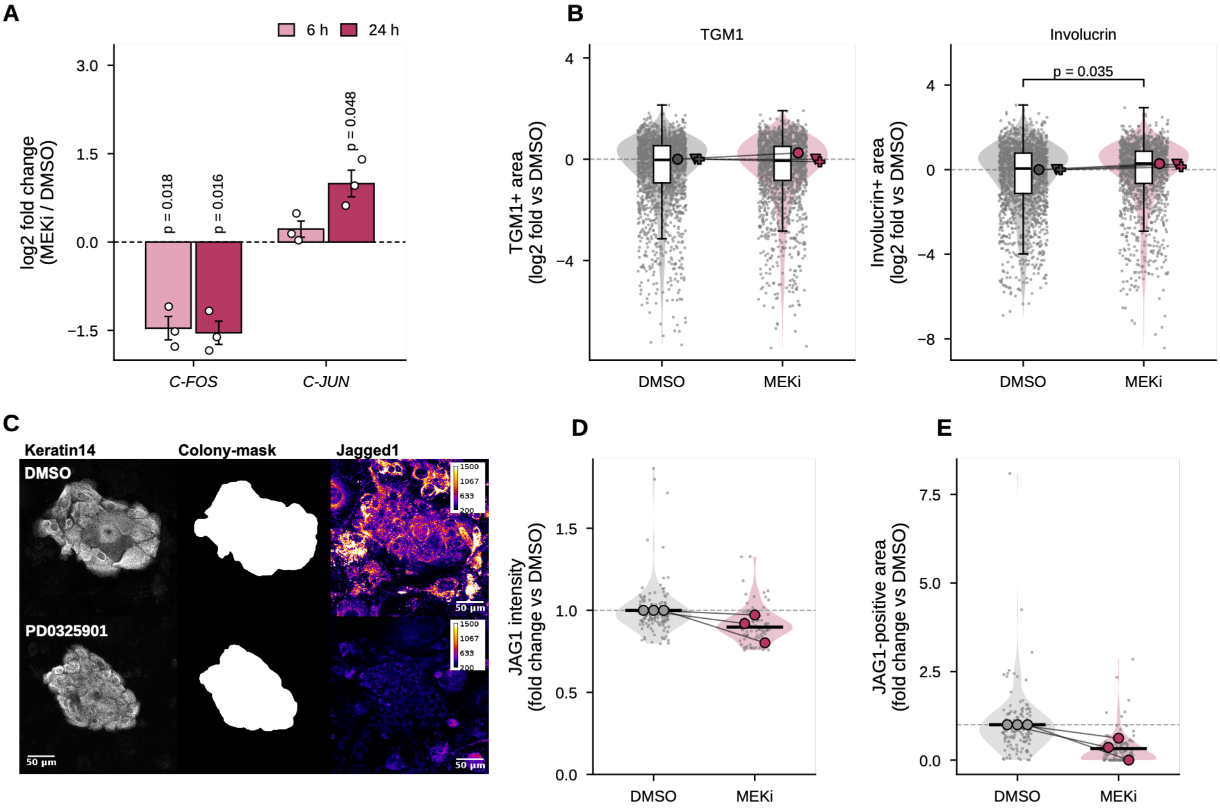


**Fig. S6: MEK inhibition lowers Jagged1 protein expression.** **(A)** RT-qPCR of the AP-1 genes *c-FOS* and *c-JUN* in PD0325901-treated (0.5 $\mu$M) cells after 6 h and 24 h, as log2 fold change relative to DMSO. Bars: mean; error bars: SEM; points: independent experiments (3 experiments for 6 h treatment, 4 experiments for 24 h treatment). p-values: one-sample t-test of $\Delta\Delta$Ct across experiments. **(B)** TGM1 and involucrin staining of K14-positive colonies after 24 h of PD0325901 vs DMSO, shown and tested as in Fig. S3B (3 plates). **(C)** Representative Jagged1 immunofluorescence of DMSO- and PD0325901-treated colonies after 24 h. Scale bar, 50 $\mu$m. **(D)** Jagged1 mean intensity per colony as fold difference compared to the same replicate's DMSO mean. Violins and grey points: colonies; large points: replicate means, joined per replicate; line: mean of replicate means. p, one-sample t-test of log2(MEK inhibition / DMSO) of the replicate means. **(E)** Jagged1-positive area per colony (Jagged1-positive area/colony area) as fold difference compared to the same replicate's DMSO mean, shown and tested as in D (3 independent experiments).

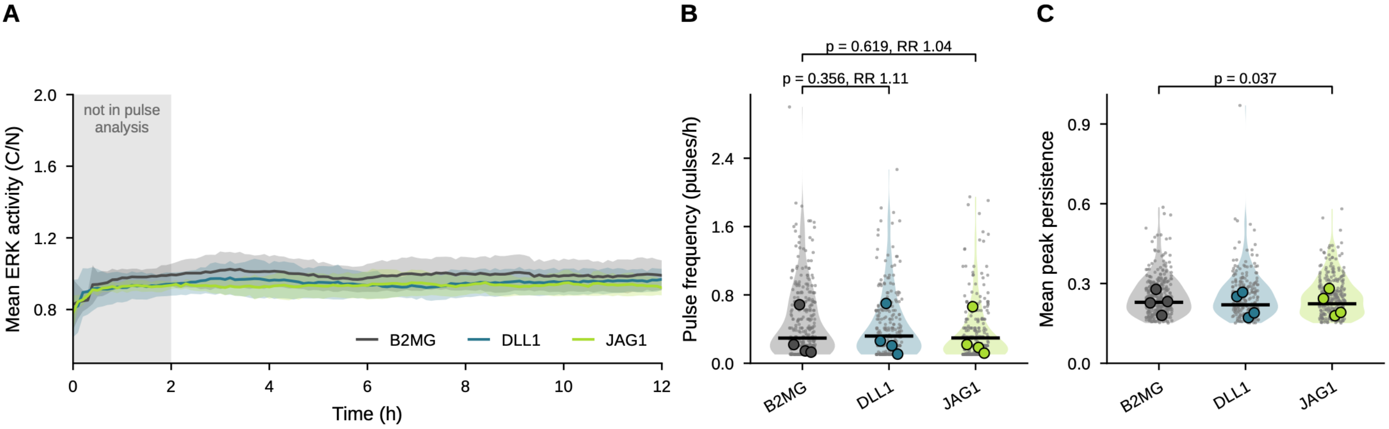


**Fig. S7: ERK activity and pulsing on ligand-coated substrates.** **(A)** Mean ERK activity (C/N) ± SEM over cells from 0 to 12 h after seeding on B2MG, DLL1, or JAG1. The shaded first 2 h were left out of the pulse analysis. **(B)** Pulse frequency (pulses per hour) of pulsing cells. Rate ratios and p-values against B2MG are from a zero-truncated negative binomial GLMM with replicate as a random effect (random intercept and treatment slope). **(C)** Mean peak persistence of pulsing cells, with p-values against B2MG. In B and C, small points are cells and large points are replicate means; the line marks the mean of the replicate means.

### Supplementary Table 1: TaqMan assays for quantitative gene expression analysis

| Gene name | Gene symbol | TaqMan assay ID |
| --- | --- | --- |
| Glyceraldehyde-3-phosphate dehydrogenase | GAPDH | Hs02786624_g1 |
| Delta-like ligand 1 | DLL1 | Hs00194509_m1 |
| Jagged 1 | JAG1 | Hs01070032_m1 |
| Jagged 2 | JAG2 | Hs00171432_m1 |

### Supplementary Table 2: SYBR Green primer sequences

| Gene name | Forward primer (5’–3’) | Reverse primer (5’–3’) |
| --- | --- | --- |
| GAPDH | GAAGAGAGAGACCCTCACTGCTG | ACTGTGAGGAGGGGAGATTCAGT |
| IRF6 | GCTCTCTCCCAATGACCTGGA | CCATGACGTCCAGCAGCTTGCTA |
| IVL | GCCTCAGCCTTACTGTGAGT | TGTTTCATTTGCTCCTGATGG |
| DUSP6 | ACCTGGAAGGTGGCTTCAGT | CTCGGTCAAGGTCAGACTCG |
| PTPN1 | TCCGACATGAAGCCAGTGAC | CAAAGGGCCCTGGGTAAGAA |
| PTPN13 | ATGCCCAAGATATTGAGAGAGC | GCAAGTTTGTTGAGGGTGCT |
| PPP3CA | GATGCAGGGTACCGCATGT | TGGAAGCCAGTATGGATGAGG |
| PPTC7 | AGGACTTCCGTAAGGGCCTC | CGTTCACACGTCCGCATTAAA |
| DUSP10 | CGTCACCACTCATCTTCCCC | ACACTGGTGAGCTTCCTCAAT |
| C-FOS | CCGGGGATAGCCTCTCTTACT | CCAGGTCCGTGCAGAAGTC |
| C-JUN | CCAAAGGATAGTGCGATGTTT | CTGTCCCTCTCCACTGCAAC |
| NOTCH1 | TCCACCAGTTTGAATGGTCA | AGCTCATCATCTGGGACAGG |
| NOTCH3 | TGGCGACCTCACTTACGACT | CACTGGCAGTTATAGGTGTTGAC |
